# A Multiscale Agent-Based Model for Oocyte Selection during Ovarian Development

**DOI:** 10.64898/2026.12.01.768535

**Authors:** Pawan Kumar, Fabien Crauste, Frédérique Clément, Chloe Audebert

## Abstract

Female mammals are born with a non-renewable pool of oocytes building the ovarian reserve. The reserve size ensues partly from a selection process occurring within multicellular germ cysts during ovarian development, and involving complex interactions between germ and somatic cells. We introduce a multiscale agent-based model for oocyte selection that embeds a minimal stochastic gene regulatory network for fate determination. The model accounts for the interactions between the germ cells and their neighbouring somatic cells within a spatially explicit 3D framework describing the structure of a germ cyst. We investigate how the germ cyst geometry affects the oocyte selection outcome and associated changes in germ cell volume resulting from cytoplasmic transfer from non-selected germ cells. The model parameters are calibrated from biological specifications. Altogether, the model generates 3D spatiotemporal distributions of germ-cell fate and monitors the stepwise commitment of germ cells into either selected oocytes or dying non-selected cells. Results provide insight into how only a selected subset of germ cells contributes to establishing the ovarian reserve.

## 1 Introduction

The ovarian reserve refers to the non-renewal pool of oocytes available in the ovaries, which is established during fetal development and gets progressively exhausted with ovarian ageing in female mammals [3, 6]. Understanding the establishment and dynamics of the ovarian reserve is crucial for the management of the reproductive lifespan.

The formation of the initial pool of oocytes available for future reproductive life is the end-point of a complex and still largely unknown developmental process. After being committed to the germline, primordial germ cells (PGCs)—immature germ cells—migrate while proliferating, and finally settle in the prospective gonad territory. There, at the oogonia stage, the germ cells undergo several rounds of synchronous mitotic divisions with incomplete cytokinesis [21], resulting in germ cell clones connected by intercellular bridges [10, 11]. Meanwhile, somatic cells are recruited from the ovarian epithelium [16], and end-up encapsulating germ cell clones into germ cysts.

Within each cyst, a selection process determines the germ cells’ fate: some of them will go on their maturation as oocytes, while the majority will undergo programmed cell death [10, 19] after providing the surviving selected germ cells with cytoplasmic content. The cell fate is controlled by antagonistic signals. Interactions between germ cells connected through intercellular bridges protect against cell death, so that highly branched germ cells are more prone to be rescued [10]. In contrast, signalling from somatic cells appears to be deleterious [19]. In nurse cells, somatic signalling eventually outweigh the protecting signalling emanating from germ cells. In the sequel, we will adopt the terminology introduced in [19], and denote the germ cells committed to oocyte fate as pro-oocyte, and the germ cells committed to death as nurse cells. Through the cytoplasmic transfer from nurse cells, the pro-oocytes accumulate organelles and grow substantially. The selection process dramatically reduces the number of post-mitotic germ cells—only roughly 15–20% persist and are available for the next step of ovarian development, after cyst breakdown, in which single oocytes get surrounded by a layer of somatic cells to form primordial ovarian follicles. Depending on the species, these events may occur during fetal development (e.g. in humans) or around birth (e.g. in rodents) [6].

Ovarian development has been the matter of a few modelling approaches, which mainly focus on the networks of connected germ cells. A review on the biophysics of *Drosophila* oogenesis synthesises quantitative models of lineage generation, asymmetric oocyte selection, and collective growth to explain how the topology of the cell lineage tree shapes fate specification [5]. Models based on replicating coupled-oscillators can simulate network formation via incomplete cytokinesis. Treating individual cells as oscillators, these frameworks ensure that each completed cycle generates a daughter node that remains diffusively coupled to the mother, reproducing diverse, species-specific branching topologies observed in invertebrates once divisions cease [26]. A graph-based probabilistic model, representing cells as nodes and intercellular bridges as edges, has shown that bridge breaking and cell loss in mammalian germ cysts is spatially selective rather than random [10], whereas another model has inferred, from experimentally measured cyst sizes, that bridge fracturing arises from stochastic cell motility [13]. Besides these germ-cell centred models, a comprehensive 2D cellular Potts model has explored different steps of oogenesis in the mouse: germ cell migration, possible guiding of migrating cells by inductive cell-cell signalling, and changes in cellular adhesion related to germ cyst breakdown [31].

In this work, we introduce an original multiscale modelling approach that focuses on the events associated with oocyte selection both on the intracellular scale (Gene Regulatory Network, GRN), the cell scale (changes in cell size, cell-cell interactions) and the cell population scale (spatial organisation, neighbouring). We consider both the germ and somatic components of the germ cysts within a 3D off-lattice agent-based framework. This off-lattice approach has proven particularly well-suited for capturing complex multiscale biological processes where emergent system-level behaviours arise from cell-cell interactions, with established applications in systems biology (e.g., [15, 28]). Our approach connects the spatial organisation of cells with a stochastic gene regulatory network described by a piecewise-deterministic Markov process (PDMP), so that cell decision making is subject to the fluctuations engendered by stochastic gene expression. The model is built on the biological hypothesis that germ cell fate decisions arise from the balance between somatic signalling and germ cell signalling. To account for the involvement of both cell types in the final fate, we design a neighbourhood score that senses the local cellular environment of each germ cell, and quantifies the relative weight of signals emanating from somatic and germ cells. This score captures implicitly, through spatial effects, the intercellular bridge connectivity, allowing us to explore how local microenvironment and gene-network stochasticity collectively influence fate selection within a cyst.

The rest of the article is organised as follows. In Section 2, we describe the modelling framework in details, including the spatial organisation of cells, the neighbourhood score associated with the local microenvironment, the stochastic GRN model, and the mechanism of cytoplasmic transfer. We then explain how we calibrate the model parameters entering the microscopic scales (GRN, neighbourhood score, signalling intensity) from macroscopic quantitative biological specifications available in the mouse species (selection rate, duration of the considered developmental windows). We describe the stabilisation method ensuring the robustness of the parameter sets corresponding to prescribed biological outputs with respect to stochastic variations, and display the overall simulation setup. In Section 3, we present the simulation outcomes, including ensemble stabilisation for reproducibility, emergent patterns of germ-cell fate specification and cytoplasmic-transfer dynamics, effects of initial cell positioning and cyst geometry, and parameter sensitivity analysis. Finally, in Section 4, we examine the implications of our findings for understanding ovarian development and outline potential directions for future research.

## 2 Methods

### 2.1 Simulation Platform: Simuscale

The model is implemented in Simuscale [2], a C++ platform for multiscale individual-based simulations. Simuscale employs a two-tier architecture separating individual cell behaviours from population-level interactions. At the microscopic level, each cell is characterised by spatial coordinates, geometric dimensions, and user-defined molecular states. At the mesoscopic level, the platform manages intercellular forces through a visco-elastic contact model, representing cells as deformable spheres with incompressible cores, which permits controlled overlap. The modular design accommodates diverse mathematical formalisms for intracellular dynamics, including ordinary differential equations (ODEs), stochastic differential equations, and hybrid frameworks such as PDMPs [17]. Simulations proceed via numerical integration with discrete updates of cellular states, positions, and spatial interactions at each timestep. Customisable output files capture complete spatiotemporal trajectories, including cell identifiers, spatial coordinates, morphological properties, living status, and molecular state evolution. Comprehensive technical specifications are provided in [2].

### 2.2 Modelling Framework

We develop a multiscale agent-based model coupling the 3D spatial organisation of a germ cyst with intracellular stochastic gene regulation. As detailed in the following subsections, the framework integrates four core components:

- a dynamic **cyst geometry** comprising a time-varying number of germ cells (*N*_*g*_(*t*)) and fixed number of somatic cells (*N*_*s*_);
- a **neighbourhood score** quantifying the balance between the number of germ and somatic cells in the local microenvironment of each germ cell;
- a **stochastic GRN** driving fate determination;
- a **volume redistribution** mechanism capturing cytoplasmic transfer.

The simulation duration aligns with the developmental window reported to span approximately 10 days in mice, extending from the establishment of post-mitotic germ cysts at embryonic day 14.5 (E14.5) through oocyte selection by postnatal day 5 (P5) [18, 19, 20, 22]. Based on these studies, we model the key phenomena occurring within this period: fate specification, cytoplasmic transfer, and nurse cell death.

Within the Simuscale environment, each—germ or somatic—cell is represented as a spherical agent with a given radius. The neighbour overlap is limited to 10%. Cell positions are fixed at initialisation, with spatial dynamics restricted to passive displacement driven by volume redistribution. The computational domain is a cube, however, since somatic cell positions are fixed, computations are limited to the germ cysts.

This implementation captures multiscale dynamics across three biological levels: molecular (GRN dynamics affecting cell fate decisions), cellular, and population (temporal evolution of the germ cell numbers and oocyte selection rate).

### 2.3 Cyst Structure and Spatial Organisation

We have initialised the model at the point when germ cells have finished proliferating and assembled into clusters surrounded by somatic cells—meaning the cyst is already formed. A representative cyst configuration contains *N*_*g*_(0) = 32 germ cells, a number chosen to reflect the maximal cyst size observed in mice [10, 12, 21].

Structurally, the cyst is modelled as a compact central aggregate of these *N*_*g*_(0) = 32 germ cells, encapsulated by a monolayer of somatic cells. Here, *r*_*g*_ (resp. *r*_*s*_) denotes the radius and *V*_*g*_ (resp. *V*_*s*_) the volume of germ (resp. somatic) cells. The two cell types are distinguished by size, with a four-fold volume difference, *V*_*g*_ ≈ 4*V*_*s*_, corresponding to a radius ratio of *r*_*g*_ = 4^1*/*3^*r*_*s*_ ≈ 1.59 *r*_*s*_. The ratio value is based on visual estimation from 2D histological sections, where germ cells appear approximately 1.5 times larger in radius than somatic cells [8, 24]. Germ cell volume varies during simulations, whereas somatic cells keep the same volume.

The number of somatic cells has been fixed from coverage constraints to *N*_*S*_ = 128. Given the radius ratio *r*_*g*_*/r*_*s*_ ≈ 1.59, we determined that approximately four somatic cells per germ cell (yielding 4 × 32 = 128 cells) are required to fully encapsulate the central aggregate of 32 germ cells. To ensure uniform coverage, somatic cell centres are distributed over the aggregate surface using a golden-angle spiral algorithm [7] (Supplementary File, Section S1). For computational tracking, somatic and germ cells are assigned global indices 1–128 and 129–160, respectively.

To assess geometry-dependent variability systematically, we have compared three architectures— spherical, ellipsoidal, and cylindrical (Figure 1) subject to equal cyst volume and cell numbers. These geometries have been chosen to reflect morphologies consistent with 2D cross-sectional observations [8, 23] and recent 3D reconstructions of germ cysts (e.g., Figure EV1 in [1]). Both the spherical (the reference geometry in this study) and the ellipsoidal geometries achieve complete encapsulation using the baseline 10% cellular overlap. The cylindrical geometry, corresponding to the largest surface area, requires somatic cells to be arranged without overlap to maximise their footprint; even so, 128 cells remain sufficient for full coverage.

**Figure 1:**
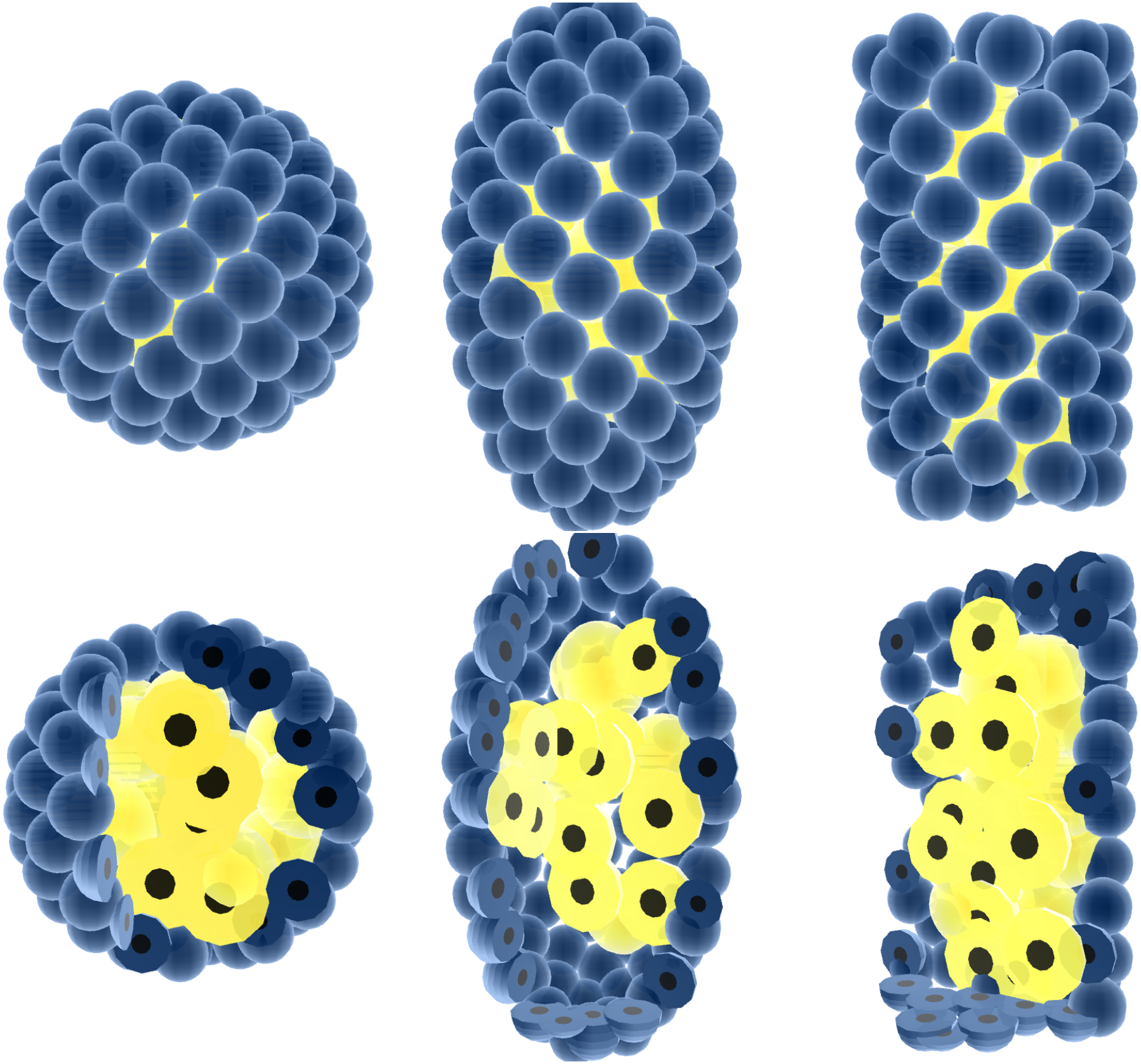
Cyst geometries: spherical, ellipsoidal, and cylindrical. Top row: 3D exterior views. Bottom row: cutaway (sectioned) views revealing the internal organisation of germ cells (yellow) and somatic cells (blue) within the structures. Black discs indicate cross-sections of incompressible nuclei.

### 2.4 Neighbourhood Score: Quantifying the Balance between Local Signals

The antagonistic signalling from germ or somatic cells creates a topographic selection gradient wherein peripheral germ cells, exposed to somatic contacts, are prone to death [19], while centrally located cells are relatively more protected [10, 11].

The neighbourhood score, *S*_*nbd*_, is defined for each germ cell as:

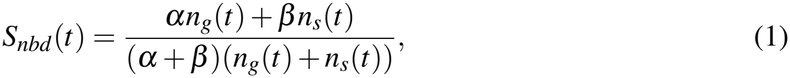

where *n*_*g*_(*t*) and *n*_*s*_(*t*) denote the numbers of germ and somatic cells, respectively, within the cell’s sensing region. The weights *α* and *β* (with *β* > *α*) represent the relative influence of each cell type; this parameterisation ensures that somatic proximity acts as a “vulnerability” factor promoting nurse fate, while germ cell surrounding provides insulation favouring the oocyte fate.

The sensing region is defined as a sphere centred on the focal cell *i* (see Supplementary File, Figure S1). To account for changes in cell volume, the sensing radius *r*_sensing_(*t*) is dynamically coupled to the focal cell’s radius, *r*_*i*_(*t*):

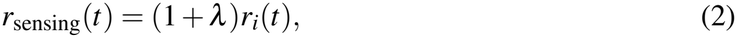

where *λ* is a dimensionless scaling factor. A neighbour cell *j* (with radius *r* _*j*_) is considered detected and counted in *n*_*g*_ or *n*_*s*_ if its volume physically intersects the sensing sphere. This corresponds to the centre-to-centre distance *d*_*i j*_ from the focal cell *i* to the neighbour cell *j* satisfying:

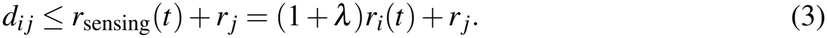

This geometric criterion (illustrated in Figure 2) is evaluated pairwise for all surrounding cells at each time step. Thus, if the focal germ cell volume changes, its sensing radius changes accordingly, potentially capturing more distant neighbours.

**Figure 2:**
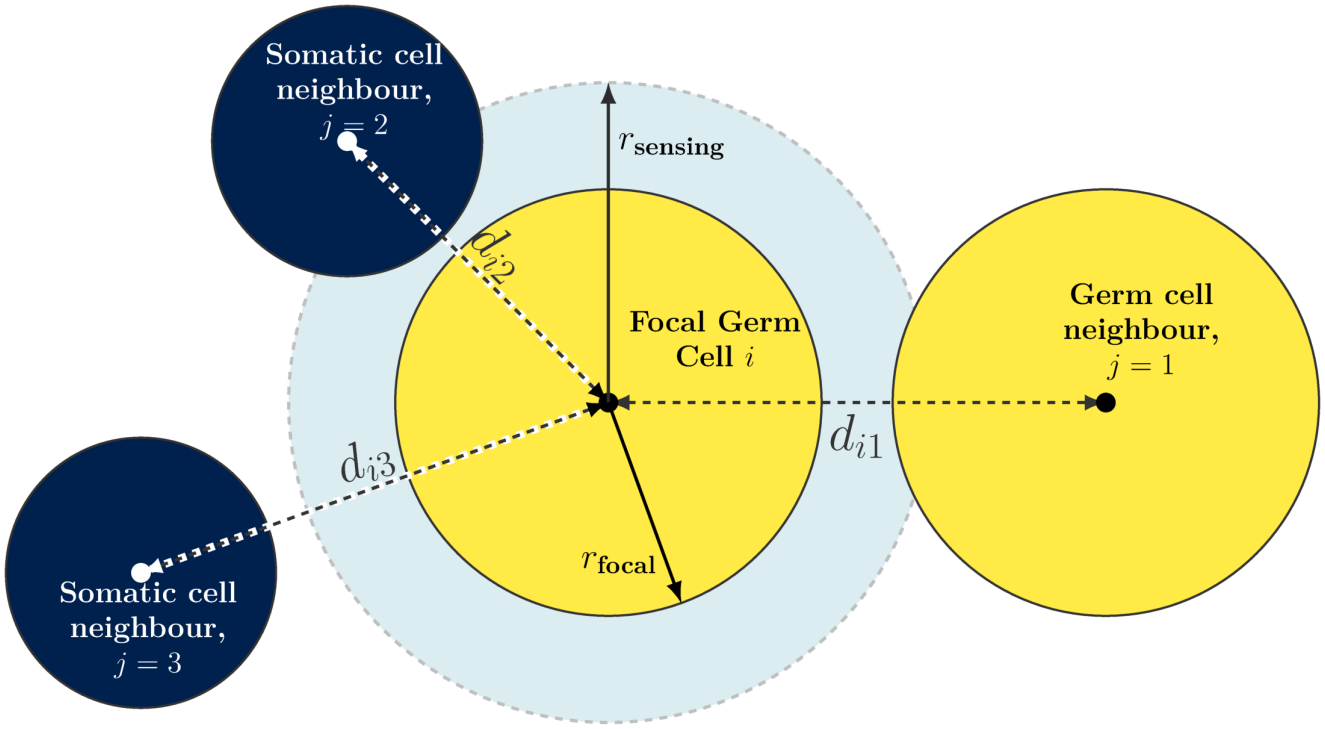
Geometric definition of the local sensing neighbourhood. A focal germ cell *i* (yellow, centre) monitors its microenvironment within a sensing radius calculated by eq. (2) (dashed boundary of the light blue zone). Neighbouring cells are detected if their volume physically intersects the sensing sphere, defined by condition (3). In this schematic: The germ cell neighbour ( *j* = 1) at distance *d*_*i*1_ and the somatic cell neighbour ( *j* = 2) at distance *d*_*i*2_ satisfy the overlap criterion; they contribute to the local counts *n*_*g*_ and *n*_*s*_ used to calculate the neighbourhood score *S*_*nbd*_ (eq. (1)). The somatic cell neighbour ( *j* = 3) at distance *d*_*i*3_ is excluded as it lies beyond the effective interaction range.

To illustrate the spatial heterogeneity captured by this metric, Figure 3 displays the initial *S*_*nbd*_ fields for representative cyst geometries. The score effectively distinguishes peripheral cells (high somatic influence) from insulated central cells (highly branched, low somatic influence).

**Figure 3:**
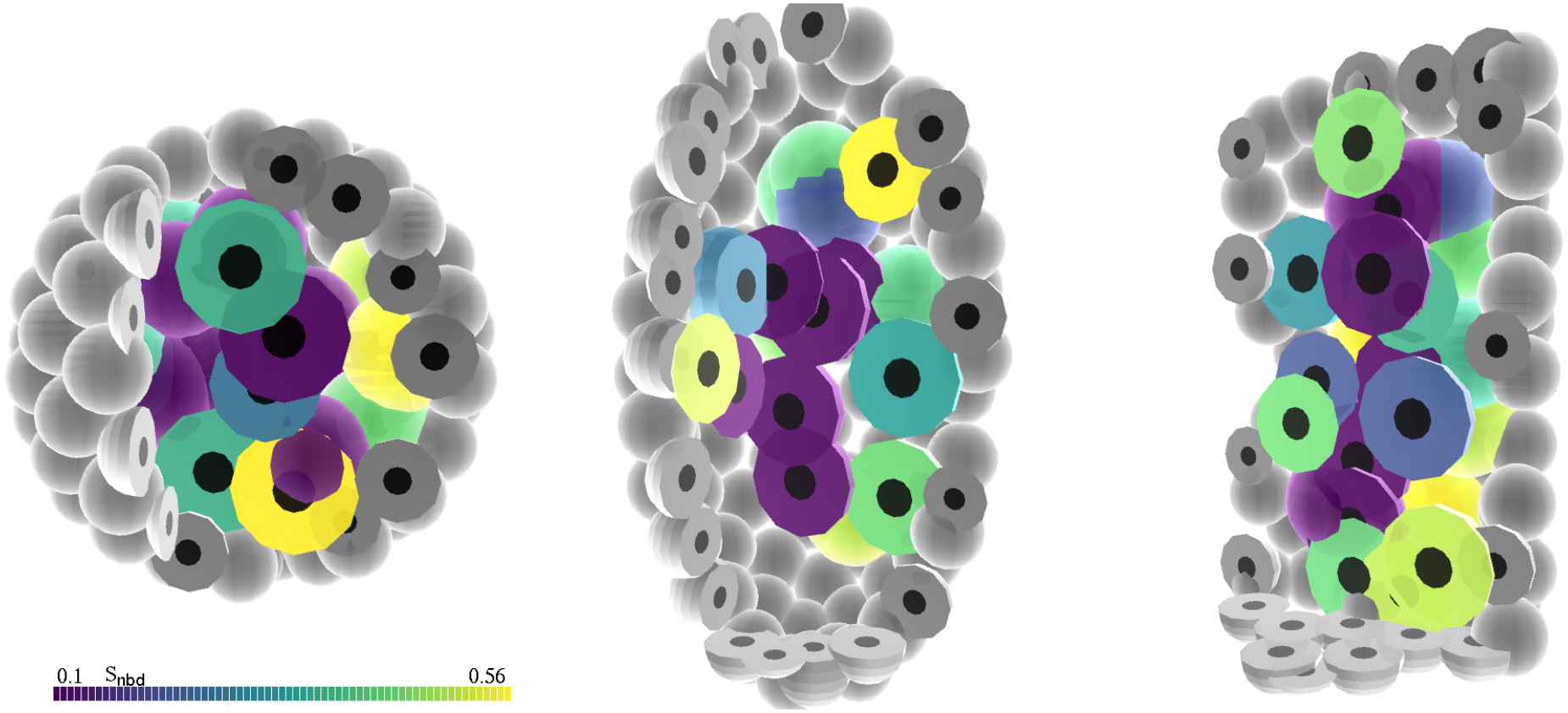
Cutaway (sectioned) views of spherical, ellipsoidal, and cylindrical cysts showing *S*_*nbd*_ for each germ cell, coloured from purple (low) through cyan–green to yellow (high), indicating increasing somatic influence. Somatic cells are rendered in grayscale; black discs indicate cross-sections of incompressible nuclei.

### 2.5 Stochastic Gene Regulatory Network

To investigate how germ cells integrate spatial cues to reach a binary fate decision, we model the underlying biological network as a minimal two-gene toggle switch (Figure 4). We denote the concentrations of mRNA and protein encoded by the pro-oocyte (*G*_*o*_) and pro-nurse (*G*_*n*_) genes as *M*_*i*_ and *P*_*i*_ (*i* ∈ {*o, n*} ), respectively. Gene expression is modelled using a PDMP framework [9, 29], which couples stochastic transcriptional bursts with deterministic dynamics.

**Figure 4:**
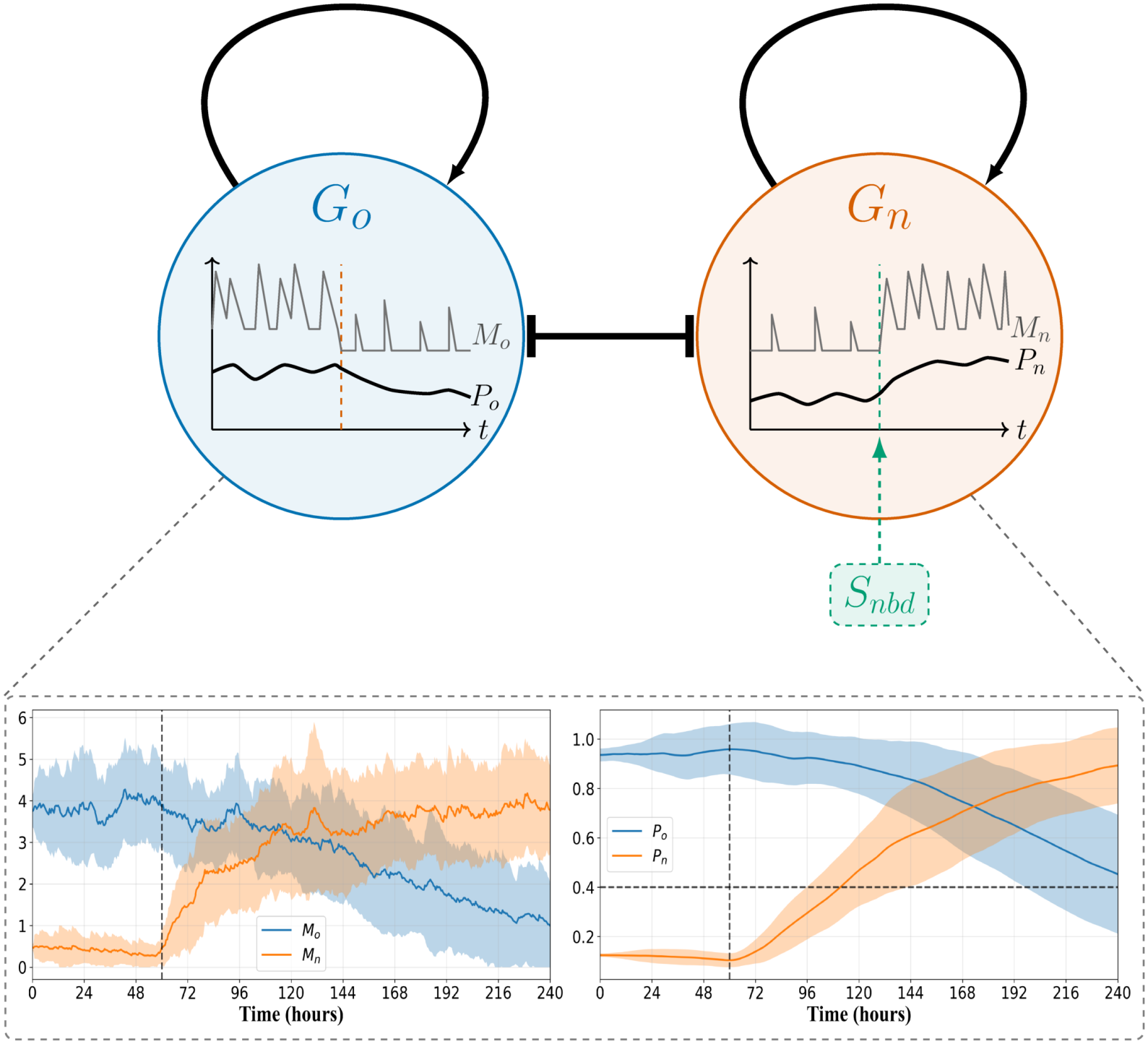
Two-gene toggle-switch regulatory network. Pro-oocyte (*G*_*o*_, blue) and pro-nurse (*G*_*n*_, orange) genes exhibit mutual cross-repression (flat-headed bar) and self-activation (arrows). Insets display representative transcriptional bursting: discrete mRNA bursts (*M*_*o*_, *M*_*n*_; thin grey traces) integrate into protein trajectories (*P*_*o*_, *P*_*n*_; thick black traces). In somatic-proximal cells, the external spatial signal (*S*_*nbd*_, teal) enhances *G*_*n*_ burst frequency. The lower panel quantifies these dynamics, showing mean mRNA and protein levels across 35 stochastic simulation replicates (shaded bands: min–max range) for an exemplary cell. Signal onset at *t* = 60 h (vertical dashed line) represses *G*_*o*_ (blue) and activates *G*_*n*_, driving *P*_*n*_ toward a fate-commitment threshold (horizontal dashed line).

In the PDMP framework, transcription proceeds via discrete bursts governed by a state-dependent point process. The waiting time between bursts for gene *i* is exponentially distributed with an instantaneous frequency *k*_on,*i*_(*P, S*_*nbd*_). Upon bursting, the mRNA copy number increases by a random amount drawn from an exponential distribution, *M*_*i*_ → *M*_*i*_ + E(*γ*), with a mean burst size of 1*/γ*. The burst frequency encodes both gene-gene regulatory interactions (*P* = (*P*_*o*_, *P*_*n*_)) and the neighbourhood score *S*_*nbd*_ as an external spatial signal, through a sigmoidal activation function:

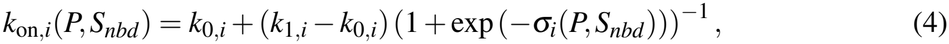

where *k*_0,*i*_ and *k*_1,*i*_ represent the minimum and maximum burst frequencies. The regulatory input *σ*_*i*_(*P, S*_*nbd*_) is formulated as:

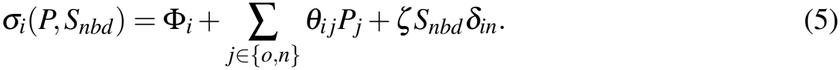

Here, Φ_*i*_ sets the basal activity level of gene *i, θ*_*i j*_ defines the gene-gene interaction matrix (positive for activation, negative for repression), and *ζ* quantifies the coupling strength of the neighbourhood score. The term *δ*_*in*_ is the Kronecker delta that restricts the neighbourhood score input to act exclusively on the pro-nurse gene (*δ*_*in*_ = 1 if *i* = *n*, and 0 if *i* = *o*). The neighbourhood score *S*_*nbd*_ acts as a spatial bias: a high score increases the probability that a cell is trapped in the nurse state, while a low score favours the oocyte fate.

Between these transcriptional bursts, mRNA and protein levels evolve deterministically according to ODEs that account for degradation and translation:

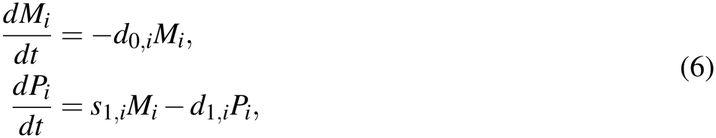

where *d*_0,*i*_ and *d*_1,*i*_ are degradation rates for mRNA and protein, respectively, and *s*_1,*i*_ is the translation rate. Figure 4 shows an example of mRNA and protein evolution over time for each gene.

### 2.6 Cell Behaviours and Properties

#### Threshold-Based Fate Specification

Fate commitment is defined in the model as the event where the protein concentration of the pro-nurse gene (*G*_*n*_) exceeds a dynamic activation threshold, [*P*_*n*_]_threshold_(*t*). Upon surpassing this threshold, the cell is programmed to irreversibly commit to the nurse identity. To prevent instantaneous commitment driven by transient stochastic fluctuations, the parameter space (calibrated in Section 2.7) is constrained such that [*P*_*n*_]_threshold_(*t*) is set sufficiently high.

#### Cytoplasmic Volume Transfer

Following fate specification, potential oocytes expand at the expense of nurse cells [11, 19, 32]. Rather than resolving precise micro-anatomical structures, we employ a nearest-neighbour approach, abstracting this transport as a directed physical volume flux.

Transfer begins once a cell commits to the nurse fate, with each donor directing flux toward its nearest non-nurse germ-cell neighbour. Each donor draws a transfer duration *T*_transfer_ from a truncated Gaussian distribution (mean *µ*_*T*_, with support [*T*_min_, *T*_max_]). The donor volume *V* (*t*) decays exponentially toward a minimum nuclear remnant *V*_nucleus_ at an adaptive rate *κ*, calculated to ensure that *V* (*t*) reaches *V*_nucleus_ by the end of *T*_transfer_:

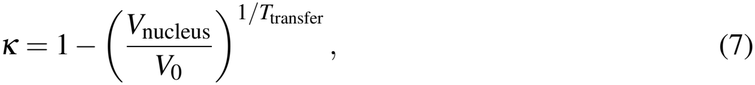

where *V*_0_ is the initial germ cell volume. At each time step Δ*t*, the donor volume evolves according to:

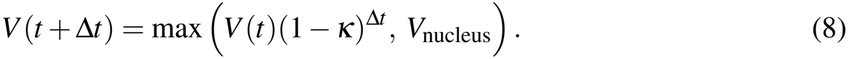

We assume a well-mixed cytoplasm in which molecular species are uniformly distributed. Consequently, the volume efflux carries a proportional amount of molecular cargo. This dictates that the concentration of proteins and mRNA in the shrinking donor remains constant (as both volume and molecular mass are lost at the same rate), ensuring nurse cells maintain their molecular identity during regression. Conversely, the receiver’s new concentration evolves dynamically as a volume-weighted average of its current state and the incoming cytoplasmic contribution.

As potential oocytes grow through incoming cytoplasm, mRNA and protein levels are possibly modified. We assume the nurse-activation threshold scales linearly with the current cell volume as [*P*_*n*_]_threshold_(*t*) = [*P*_*n*_]_0_*V* (*t*)*/V*_0_, where [*P*_*n*_]_0_ is the baseline activation threshold at the initial volume.

This ensures larger cells require proportionally more *P*_*n*_ molecules to trigger the nurse fate.

#### Passive Displacement and Death

As donor cells shrink and receivers grow, the Simuscale framework resolves passive mechanical repositioning via cell-cell contact forces. Nurse-cell programmed death is triggered when the donor volume reaches the nuclear remnant volume *V*_nucleus_, at which point the cell is removed from the simulation.

### 2.7 Model Calibration and Parameters

To ensure biological realism, parameters are either derived from established literature on analogous systems or calibrated to reproduce macroscopic experimental outcomes observed during mouse oogenesis [11, 19]. The complete set of baseline parameters, organised by functional category, is summarised in Table 1, while a comprehensive detailing of biological justifications, parameter bounds, and geometric initialisations is provided in Supplementary File, Section S2. Specifically, the framework is tuned to satisfy the following specifications:

- **Oocyte Selection Rate:** A final selection of 6 ± 1 surviving oocytes per cyst, consistent with the observed survival rates of approximately 20% in mice [11, 19].
- **Fate Commitment and Growth Dynamics:** Sequential commitment of the non-selected germ cells to the nurse fate, followed by stepwise cytoplasmic transfer and subsequent programmed cell death. Following possibly multiple events of cytoplasmic transfer, surviving oocytes achieve an approximate 4-fold increase in volume by P5 relative to their initial E14.5 state [11, 19].

**Table 1.**
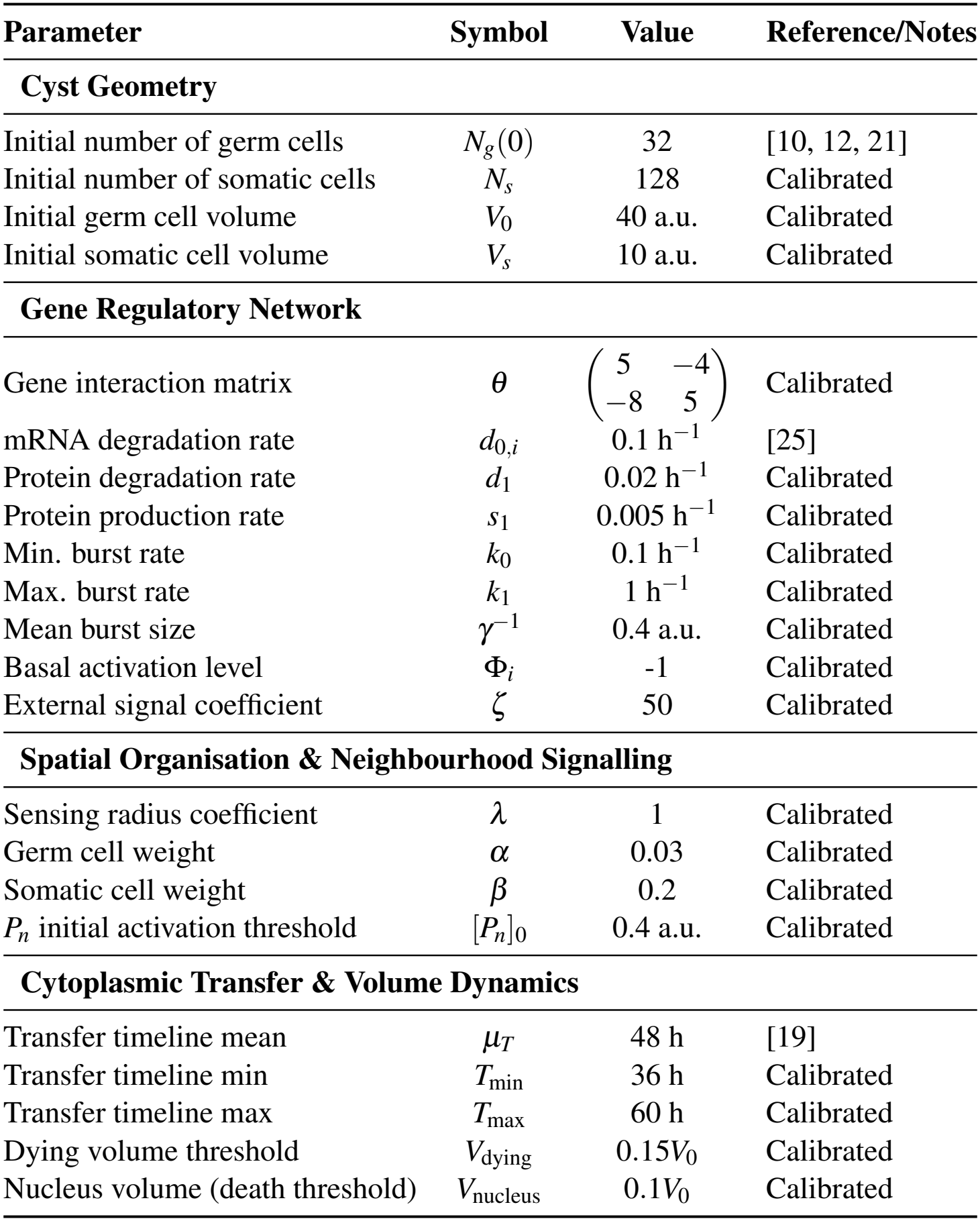
Model parameters and baseline values used in simulations.

To achieve these benchmarks across multiple scales, we have adopted a hierarchical calibration strategy. We have progressively set the parameter values by first tuning the stochastic GRN dynamics, then coupling spatial signalling via the neighbourhood score, and finally integrating the cytoplasmic transfer process. We have also performed a local sensitivity analysis to assess the robustness of the model outputs to parameter variations within biologically plausible ranges.

### 2.8 Simulation Protocol and Computational Implementation

As outlined in Section 2.2, the simulation spans a 240-hour (10-day) developmental window. A timestep of Δ*t* = 0.5 h is selected to balance computational efficiency with the temporal resolution required to capture gene regulation, fate commitment, and volume dynamics.

#### 2.8.1 Simulation Workflow and Data Output

The simulation proceeds through a sequential update cycle at each timestep, integrating spatial, molecular, and fate-determining processes:

1. **Spatial Update:** Cell coordinates are iteratively adjusted to resolve physical overlaps, immediately followed by the recalculation of the neighbourhood score (*S*_*nbd*_) for each germ cell.
2. **Molecular Update:** Protein and mRNA concentrations evolve according to the PDMP formulation of the GRN.
3. **Fate Commitment Assessment:** If a germ cell’s pro-nurse protein level (*P*_*n*_) exceeds the volume-scaled activation threshold [*P*_*n*_]_threshold_(*t*), it irreversibly commits to the nurse identity and locks onto its nearest non-nurse neighbour as a receiver.
4. **Cytoplasmic Transfer:** Volume and proportional regulatory factors are transferred from nurse cells to their designated receivers according to an exponential decay schedule.
5. **Cell Death Check:** Cells reaching the minimum volume limit (*V* ≤ *V*_nucleus_) are removed from the domain.

This five-step cycle is executed over 480 discrete timesteps.

#### 2.8.2 Determining Simulation Replicates for Stochastic Stabilisation

Given the stochastic nature of the PDMP framework and the sensitivity of fate outcomes to transcriptional bursting dynamics, a single simulation trajectory cannot fully characterise the developmental process. We therefore adopt a multi-run approach to ensure that model outputs are robust to stochasticity-induced variability. To determine how many replicates are required to obtain statistically stable estimates without unnecessary computational expense, we systematically monitor key metrics as the simulation pool grows larger.

For each parameter configuration, we execute up to 500 independent replicates. Following the approach outlined by [14, 27], we calculate the cumulative mean number of surviving oocytes (*µ*) and its coefficient of variation (*CV*, defined as the ratio of the standard deviation to *µ*), updating these metrics iteratively with each additional replicate. To determine when additional runs yield diminishing informational returns, we apply a sliding-window analysis across five consecutive sample sizes. Stabilisation is considered achieved when both of the following criteria are satisfied simultaneously across all five steps within the window:

1. **Mean Stability:** The absolute change in the cumulative mean between consecutive replicates is constrained within a strict threshold: |*µ*_*i*_ − *µ*_*i*−1_| ≤ 1, where *µ*_*i*_ denotes the mean count computed across the first *i* replicates for a given cell population. This ensures that the estimated average for each cell type stabilises to within a one-cell interval.
2. **CV Stability:** The relative change in the coefficient of variation as the sample size expands is required to remain below 5%:

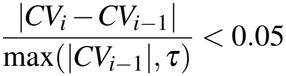

The denominator includes a small regularisation constant (*τ* = 10^−8^) to prevent numerical instability when *CV*_*i*−1_ approaches zero. This threshold ensures that estimates of outcome variability for all cell populations stabilise while keeping the overall simulation process computationally tractable.

#### 2.8.3 Computational Infrastructure and Implementation

Simulations are executed via a custom C++ implementation built upon the Simuscale framework [2]. Rather than using Simuscale as out-of-the-box software, we utilise its modular architecture: while the core handles baseline biomechanical interactions, most of the framework—including the stochastic GRN and cell-specific processes—is explicitly self-implemented as custom modules. We adopt a two-tiered computing strategy: broad parameter exploration on a cluster via MPI parallelisation, and high-resolution statistical replicates on standard workstations via shared-memory multiprocessing. Python scripts handle post-processing and visualisation. Complete source code is available in the code repository (see Code Availability).

## 3 Results

### 3.1 Ensemble Stabilisation Ensures Reproducible Outcomes

Given the inherent stochasticity incorporated into the model—both within the GRN and the randomly distributed rates governing cytoplasmic transfer—ensuring statistically robust outcomes is essential. As detailed in Section 2.8.2, we implement a stabilisation analysis using a sliding-window approach to determine the minimum number of replicates required for stable results. We monitor the stabilisation of the mean and coefficient of variation (CV) across up to 500 replicates for diverse parameter regimes.

Figure 5 illustrates the number of replicates required to reach statistical stabilisation at key simulation timepoints. This analysis covers a broad range of parameter configurations—–including both the baseline values used in this study and less favourable regimes—to determine the point at which additional replicates no longer meaningfully affect the results. For each timepoint, we identify the specific replicate count where the stability criteria for both the mean and CV are simultaneously satisfied within the sliding window (see Section 2.8.2). The violin plots show the distribution of these requirements, capturing the inherent variability introduced by the stochastic model components. The plots reveal that, for all three timepoints, the median stabilisation occurs with fewer than 20 replicates, and in every tested configuration, stabilisation is reached within 35 replicates. To ensure robust results across the entire parameter space, we conservatively set 35 replicates as the standard ensemble size for all 240-hour simulations, providing a balance between computational efficiency and statistical reliability.

**Figure 5:**
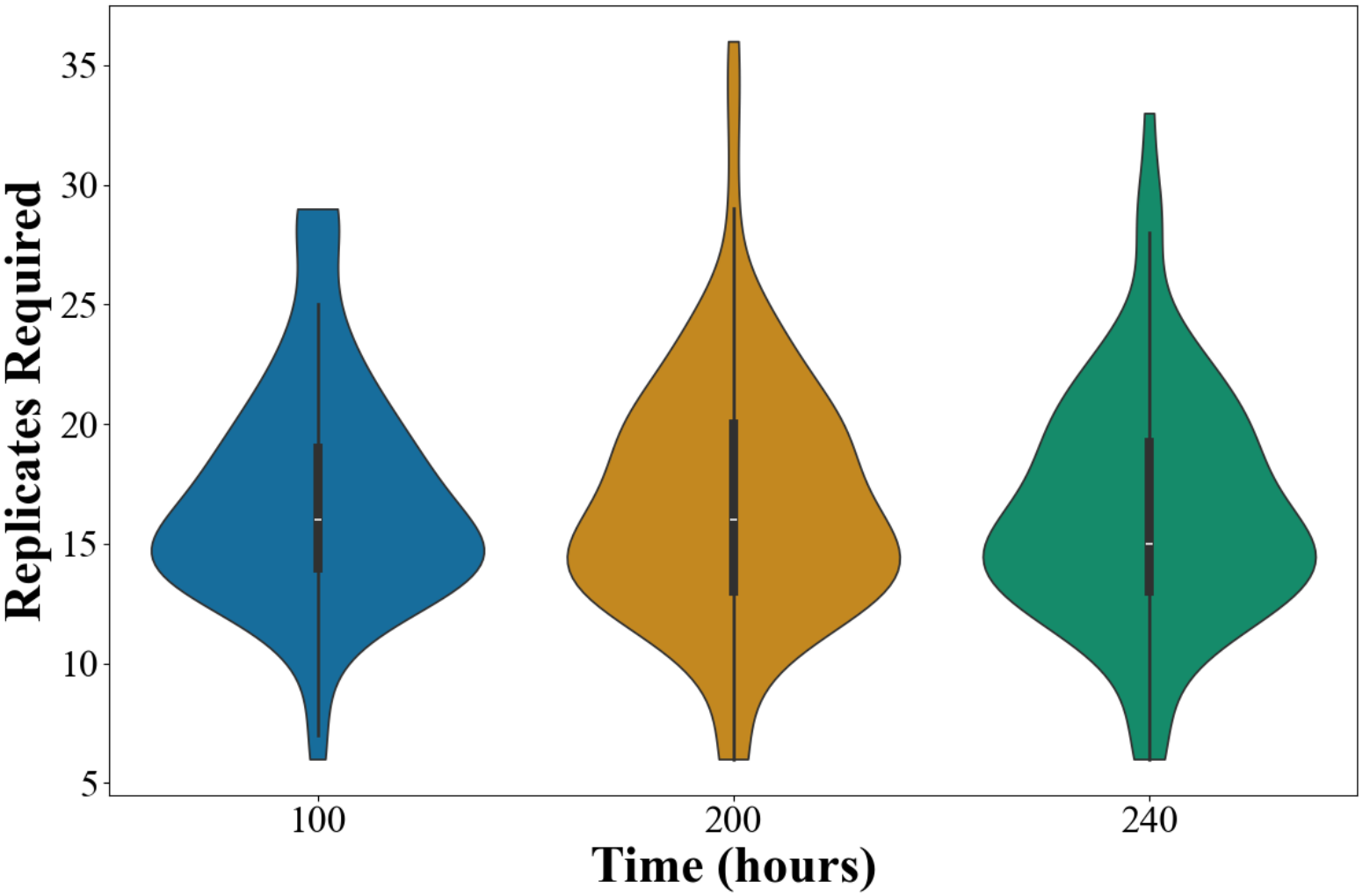
Stabilisation analysis for oocyte selection rates. Distributions indicate the replicates required to satisfy mean and CV stability criteria.

### 3.2 Model Recapitulates Germ Cyst Population Dynamics

The model recapitulates the population-level dynamics specified by the calibration targets in Section 2.7. Over the 240-hour simulation window, the model captures the transition from an initially homogeneous cluster of 32 germ cells to a heterogeneous structure (mixture of nurse cells and pro-oocytes). Figure 6 shows the characteristic decline in total germ-cell numbers, primarily reflecting progressive commitment to the nurse fate, followed by cytoplasmic transfer and nurse cell elimination. Nurse-cell numbers initially increase, reach a transient peak, and then decline to fewer than one cell on average by the end of the simulation, reflecting progressive and asynchronous nurse-cell turnover. By the end of the simulation, the cells escaping the nurse fate receive transferred cytoplasm, and persist while surrounding donor cells are depleted. The number of surviving cells (pro-oocytes) converges to approximately 6 ± 1 cells, aligning with the expected outcome from the calibration procedure. Overall, these temporal trends and the proportional survival rates are consistent with the dynamics reported experimentally [11, 19]. Local sensitivity analyses demonstrate that these population outcomes remain robust to parameter variations around the baseline values (Supplementary File, Section S3). Furthermore, reducing the volume transfer rate delays the peak of the nurse-cell population and decelerates germ-cell depletion (Supplementary File, Figure S4), demonstrating that cytoplasmic transfer kinetics modulate the pace of nurse-cell elimination.

**Figure 6:**
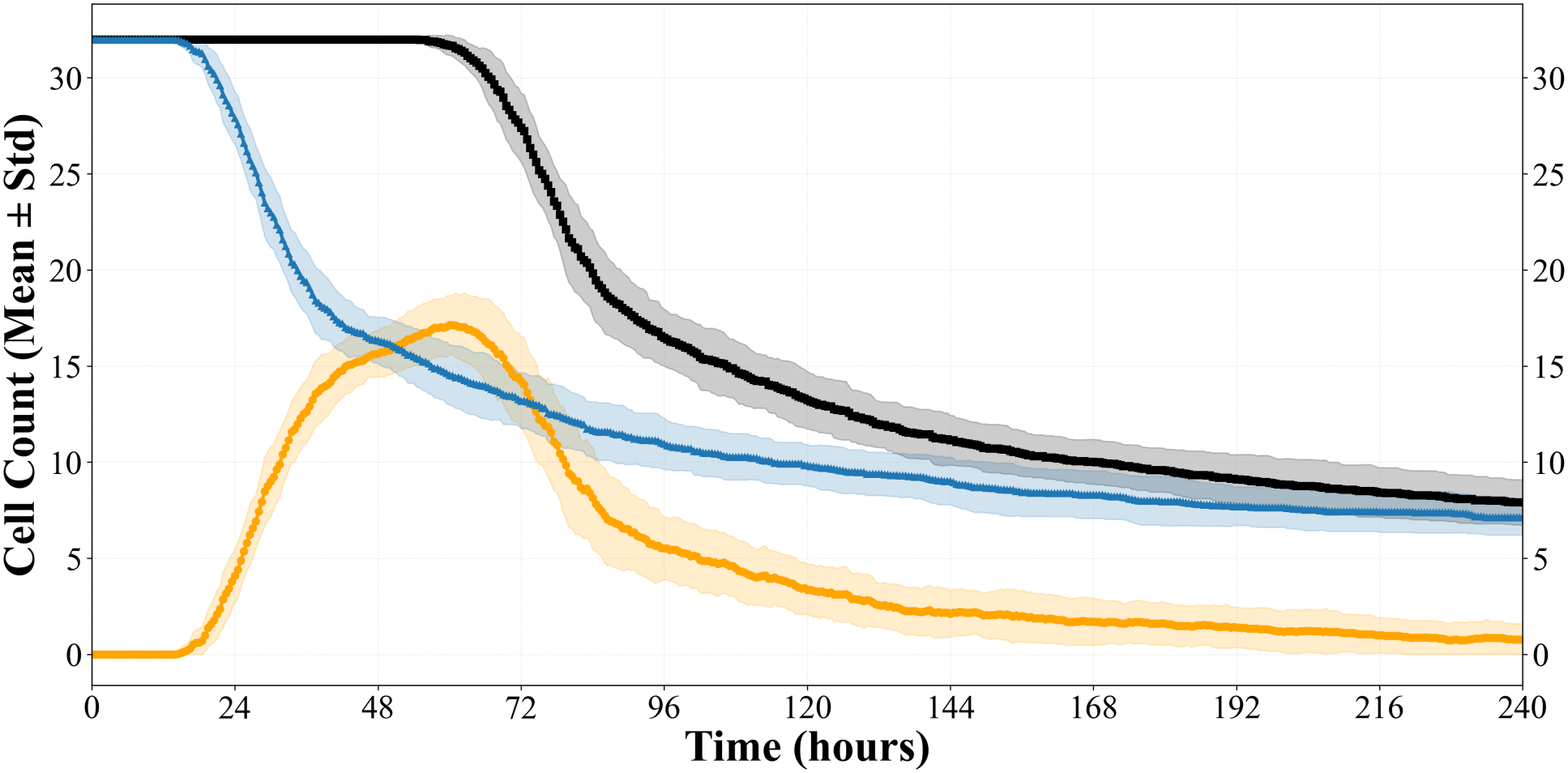
Temporal evolution of cell counts in spherical cysts over 240 hours. Solid lines represent mean counts for total germ cells (black), nurse cells (yellow), and non-nurse germ cells, ultimately the surviving oocytes (blue) across 35 replicates; shaded regions indicate standard deviation.

### 3.3 Cytoplasmic Transfer Drives Volume Redistribution

Beyond changes in cell numbers, oocyte selection involves a pronounced redistribution of cellular mass. We quantify germ-cell volume trajectories over time to characterise how cytoplasmic transfer shapes the emerging volume heterogeneity within the cyst.

Because all germ cells start with identical initial volumes, the evolution of the current-to-initial volume ratios shown in Figure 7 reflects the progressive divergence in absolute cell sizes over the 240-hour window. Future oocytes undergo significant hypertrophy, reaching an average volume increase of approximately 4-fold. In contrast, nurse-fated cells experience a volume reduction, remaining below their initial volume prior to removal. The broad min–max range observed in the oocyte population reflects variability in cytoplasmic transfer rates and the number of transfers received across replicates. 3D spatiotemporal evolution videos for each cyst geometry (spherical, cylindrical, and ellipsoidal) are provided in the code repository.

**Figure 7:**
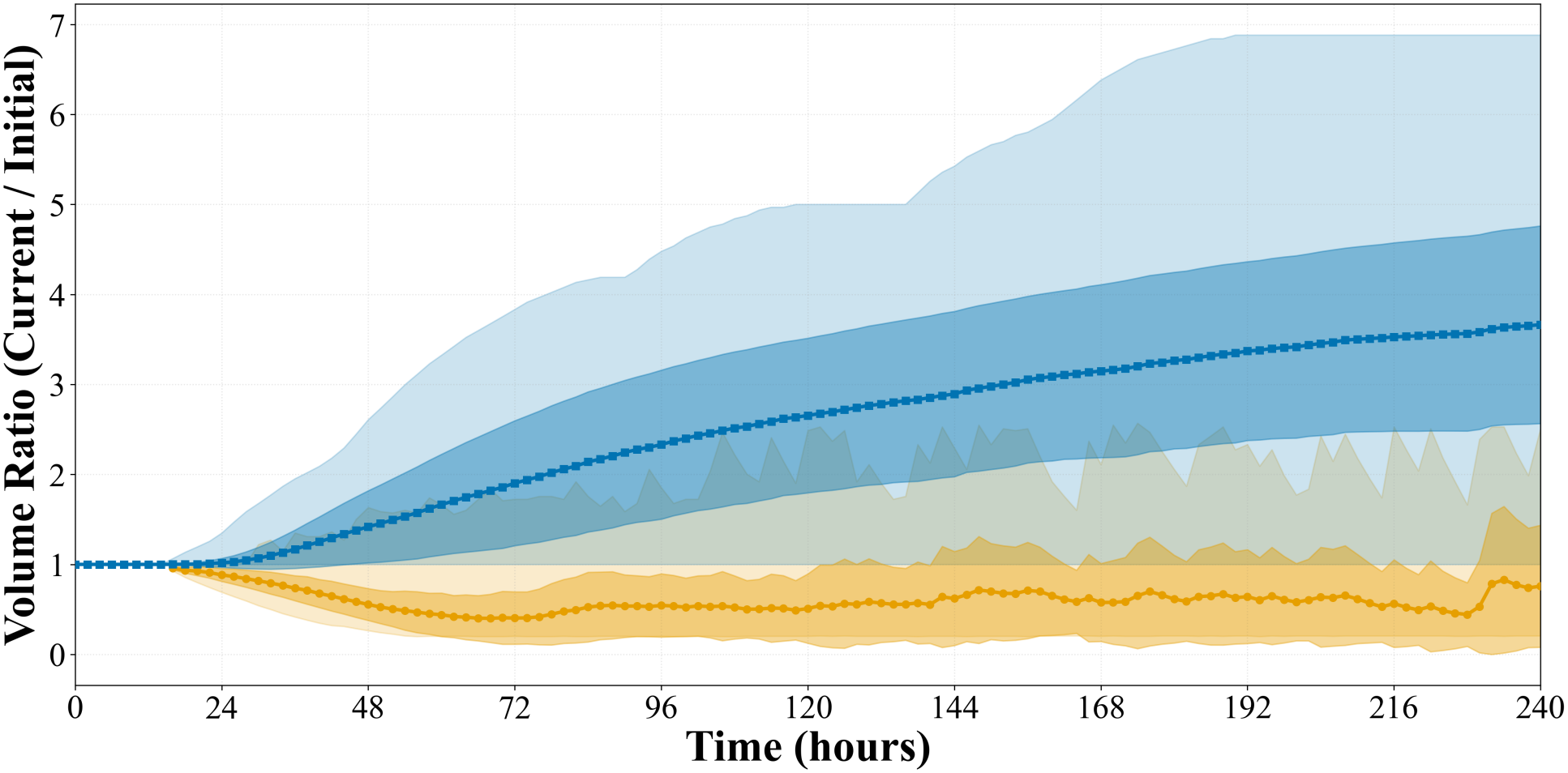
Volume ratio (current/initial) of germ cells in spherical cyst simulations over 240 hours, categorised by terminal fate. Solid lines denote the population mean; shaded bands indicate ±1 s.d. (darker) and the full min–max range (lighter, encompassing all cell trajectories including the transient volumetric spikes of extreme outliers) across cells within each fate group. Orange: nurse-fated cells; Blue: oocyte-fated cells.

The volume trajectories reveal a distinct relationship between the magnitude of volume accumulation and terminal cell fate. While some nurse-fated cells receive early transfers—temporarily reaching up to a 1- or 2-fold volume increase—these increments are ultimately insufficient to prevent their commitment to the nurse fate. In contrast, surviving oocytes undergo stepwise cytoplasmic accumulation across multiple transfer events, driving sustained growth that culminates in an approximately 3 – 4-fold increase relative to their initial volume. This contrast suggests that only cells receiving cytoplasm from multiple donors accumulate sufficient volume to escape the nurse fate and persist as oocytes.

Noticeably, although the mean trajectories and standard-deviation bands separate early, the broad min–max ranges overlap throughout the entire simulation. Thus, cell volume differentiates the populations on average but does not, by itself, permit unambiguous inference of fate for individual cells.

### 3.4 Initial Positioning: A Bias, Not a Determinant of Fate

Since the neighbourhood score directly couples spatial organisation to the GRN dynamics, we track representative cells across the reference spherical cyst to evaluate the relationship between initial spatial location and volume dynamics (Figure 8). We provide a complete overview of fate outcomes for all 32 germ cells across 35 simulation runs in Figure S5 of the Supplementary File.

**Figure 8:**
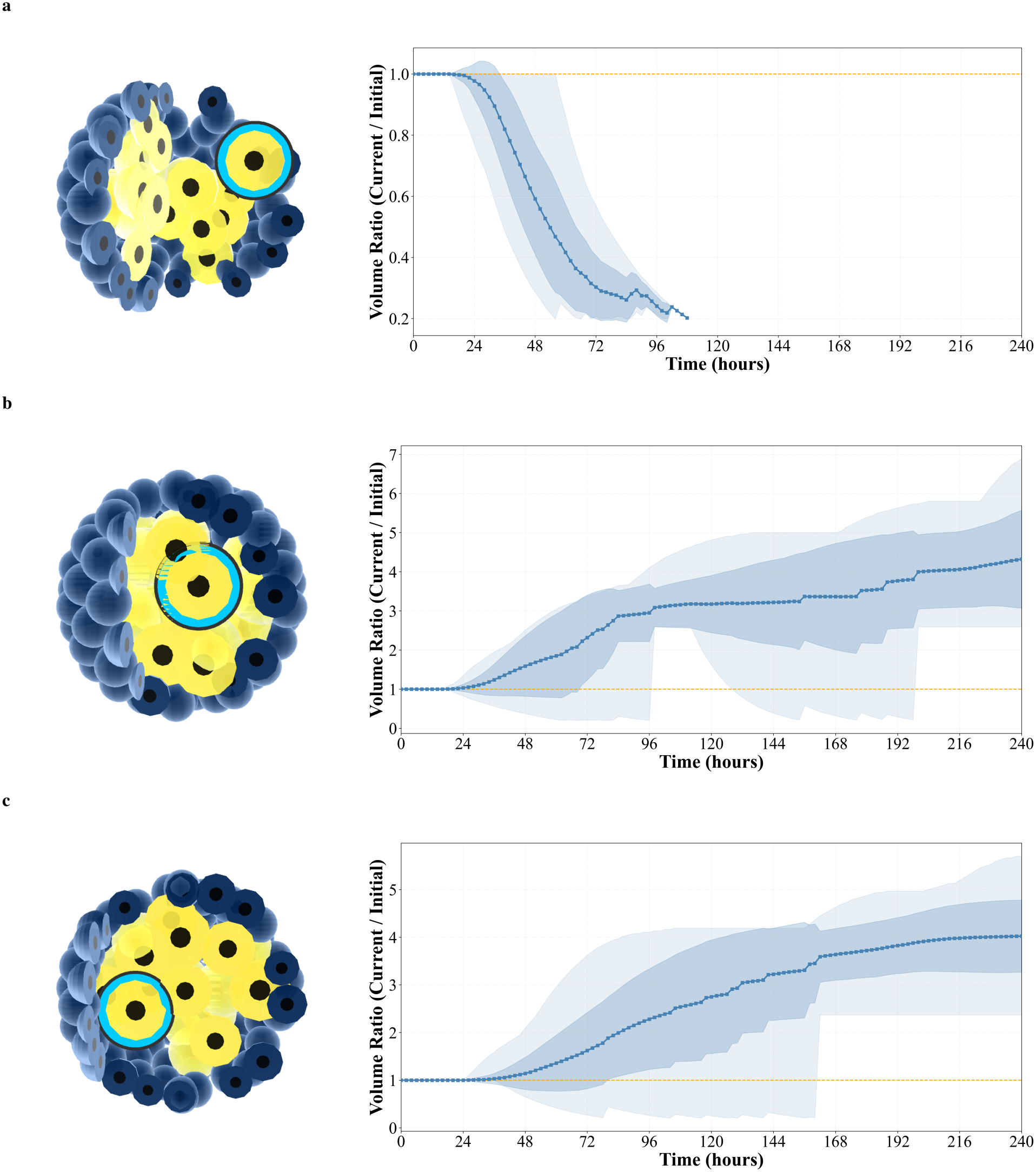
Volume evolution of representative germ cells based on their initial spatial positions. **Left:** Initial cyst configuration with germ cells (yellow) and somatic cells (blue); highlighted germ cells are encircled in cyan. **Right:** Volume evolution over 240 hours showing the envelope of individual stochastic trajectories (shaded blue region) across 35 simulation replicates for each cell, with the mean trajectory shown as a bold blue line; the orange dashed line indicates the initial volume. Panels show a peripheral cell (a), a central cell (b), and an intermediate cell (c).

In the simulation, a centre-to-periphery gradient influences the initial fate trajectories. Peripheral cells, such as Cell 134 (Figure 8a), share extensive contact with the somatic layer, resulting in high *S*_*nbd*_. This elevates the external signalling input (*ζ S*) to the GRN, influencing subsequent nurse-cell differentiation across all 35 simulation replicates (Supplementary File, Figure S5). Conversely, central cells, such as Cell 144 (Figure 8b), are insulated from somatic signals by their neighbours; they register low *S*_*nbd*_ scores, promoting sustained volume growth and oocyte fate in the vast majority of runs (*>* 94%).

While cells at distinct geometric extremes consistently follow these expected paths, fate outcomes remain variable for cells in intermediate regions, as exemplified by Cell 145 (Figure 8c). Across 35 simulation replicates, this cell commits to the nurse fate in ∼29% of runs and survives as an oocyte in ∼71% of runs (Supplementary File, Figure S5). This variability demonstrates that while initial position correlates with a fate propensity, final commitment in the model relies on the integration of spatial cues, stochastic gene expression, cumulative volume changes, and the fates of neighbouring cells.

Systematic tracking of terminal oocyte origins across all replicates confirms this probabilistic bias: while surviving oocytes arise predominantly from the sheltered central core, they also regularly emerge from intermediate and peripheral positions (Supplementary File, Figure S5).

### 3.5 Cyst Geometry Reshapes Signalling and Fate Dynamics

To assess how cyst architecture influences the multiscale dynamics, we have simulated spherical, cylindrical, and ellipsoidal cysts using the parameter set calibrated exclusively on spheres, providing a rigorous test of model transferability.

#### Geometry Modulates the Signalling Landscape

We have quantified geometry-induced changes in the signalling environment by analysing the hourly mean *S*_*nbd*_ of non-nurse cells in each simulated cyst using Generalised Estimating Equations (GEE). Treating each simulation run as a cluster accounts for correlation among repeated hourly measurements within each run, and geometric effects are assessed with joint Wald *χ*^2^ tests (Supplementary File, Section S4). The cyst geometry significantly affects the initial signalling level (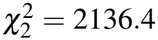, *p <* 0.001): Prior to cytoplasmic transfer (*t* = 0 h), cylindrical cysts show a 17.5% higher *S*_*nbd*_ than spheres, consistent with increased somatic contact among germ cells confined near flat boundaries, whereas ellipsoidal cysts show a 9.3% lower value, as more centrally positioned germ cells are *sheltered* from somatic contact. These differences evolve over time (geometry-by-time interaction :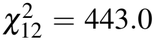, *p* < 0.001). Over 240 h, *S*_*nbd*_ in spherical cysts declines by ∼39%, whereas cylindrical cysts remain elevated, reaching 1.85 times the spherical value at *t* = 240 h. The neighbourhood score in ellipsoidal cysts overtakes the score in spheres between 24 and 48 h, reaching 1.53 times the spherical value at *t* = 240 h (Figure 9A). This score reversal stems from spatial reorganisation following nurse-cell elimination, where passive displacement of remaining germ cells toward boundary regions increases their somatic contact relative to spherical cysts.

**Figure 9:**
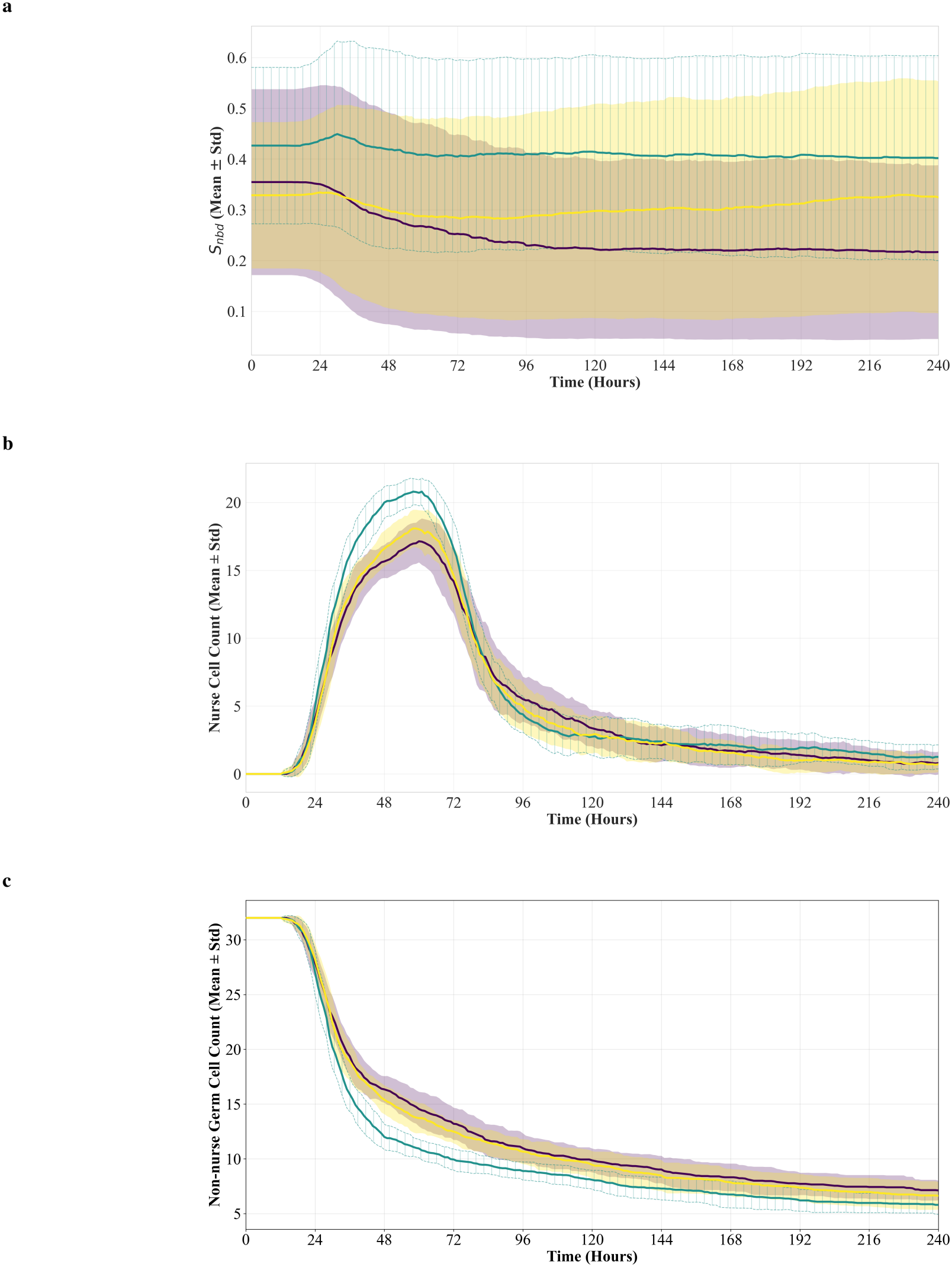
Impact of cyst geometry on microenvironmental signalling and fate progression kinetics. **(a)** Temporal evolution of mean *S*_*nbd*_ across non-nurse germ cells in spherical (dark purple), cylindrical (teal), and ellipsoidal (yellow) cysts. Solid lines denote mean values across 35 simulation replicates; shaded regions indicate standard deviation (±SD; semi-transparent bands for sphere and ellipsoid, dashed vertically hatched bands for cylinder). **(b–c)** Population dynamics showing nurse-cell differentiation (b) and of non-nurse germ cells (c), which at the end of the simulation correspond to the surviving oocytes. All geometries exhibit the same qualitative sequence of development despite differences in temporal timing and transient population magnitudes.

#### Geometry Modifies the Timing and Magnitude of Fate Progression

All three geometries retain the same broad pattern of nurse-cell production and total germ cell depletion, but their temporal trajectories differ quantitatively. Geometry modifies the rise, peak, and decline of nurse-cell abundance (geometry-by-time interaction: 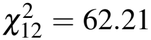, *p* < 0.001). Specifically, the cylindrical geometry accelerates nurse-fate commitment, consistent with the elevated neighbourhood score observed in this shape (Figure 9A), despite no detectable baseline difference at *t* = 0 h (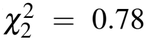*p* = 0.679; Figure 9B). Pro-oocyte depletion is likewise geometry-dependent (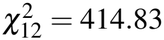, *p* < 0.001; Figure 9C). Thus, cyst geometry alters the timing and magnitude of transient fate progression without changing its qualitative direction, demonstrating qualitative robustness in overall fate dynamics despite statistically significant temporal trajectory variations.

## 4 Discussion

Oogenesis is a long-lasting process spanning from early embryonic development throughout the reproductive life of female mammals. All along oogenesis, germ cells interact with one another and with somatic cells, leading to their co-differentiation and the shaping and maturation of ovarian follicles up to ovulation. Yet, the ovulatory fate is an exception, and the vast majority of germ cells are committed to die, disappearing even before being enclosed in a follicle. Despite the apparent waste of such drastic selection, each player participates in the proper and regular supply of female gametes over the reproductive lifespan. Oocyte selection among oogonial cells within germ cysts is an intensive selection step whose underlying mechanisms remain largely unknown and a matter of active debate [30].

In this work, we have focused on the critical role of germ–germ and germ–somatic interactions, modulated by spatial cues, in governing germ cell commitment towards oocyte or non-selected fates. We have investigated this cell decision-making within a multiscale framework embedding the GRN, cellular, and (sub)population levels.

Two major ingredients control each cell fate: a stochastic GRN including a toggle-switch component, eventually triggering cell commitment, and a signalling input aggregating cell interactions. The signalling input is derived from a synthetic neighbourhood score computed on an anatomically realistic germ cyst, accounting in a compact way for the antagonistic effects of germ and somatic cells. This formulation only implicitly accounts for the protective effect of germ cell branching, so that we do not need explicit assumptions on the mono- or polyclonal composition of the germ cyst [12, 13]. On the other hand, it captures subtle spatial effects of the cell micro-environment, such as those observed at the edges or poles of cylindrical or ellipsoidal germ cysts (Figure 9A). The signalling input in turn impacts the GRN dynamics, such that a “sufficiently” elevated and persistent deleterious signal commits a cell to the dying fate. For the sake of parsimony, we have designed a minimal GRN with two antagonistic genes, each interpreted as the collective activity of groups of either pro-selection genes (e.g., *Nobox, Lhx8, Nlrp5, Filia, Tle6a*) or counterselective genes (e.g., *Fst, Ptn, Wt1*) [19]. A natural extension is to complete the GRN and infer a comprehensive GRN from available scRNA-sequencing studies [18].

The molecular cell commitment is followed by events observable at the cell level, which mainly boil down to changes in cell volume, namely transfers from donor to receiver cells. The first germ cells committed to a nurse fate fuel their closest (non-nurse) cells and ultimately disappear. For the receiver cells, this is only one step towards selection, and several are needed before commitment to the oocyte fate.

Meanwhile, the remodelling following nurse cell death modifies the microenvironment so that individual germ cell fate may remain undecided until the end of selection. In our framework, both transfer and cell death events are purely phenomenological, since we are interested in their consequences rather than their underlying mechanisms. Somatic-cell-derived acidic cytoplasmic vesicles [19] and autophagy [32] have been proposed to trigger germ-cell death. Meanwhile, the relative contributions of cytoplasmic transfer through intercellular bridges [19] and phagocytosis-based engulfment [32] to oocyte volume increase remain an active area of study. Indeed, both hypotheses are reconcilable when considering that germ cell selection is a step-wise process involving different mechanisms during early commitment and late oocyte differentiation, as in our approach.

The investigation of oogenesis is further complicated by the asynchrony and anisotropy of ovarian development [4], with oogonial mitosis, meiotic entry, cyst formation and breakdown, and primordial follicle assembly overlapping in time. To bypass this difficulty, we have modelled an idealised, yet representative, germ cyst, endowed with realistic quantitative features. Parameterised using available mouse-specific data, the framework is easily extensible to other mammals.

We have first set the initial germ cell number per cyst to 32, matching the average clone size at the onset of selection (E14.5) [10, 12]; although close to a maximal cyst size [10], this number is high enough to compute a meaningful selection rate (15–20%). We have then derived somatic cell numbers from the germ-to-somatic ratio and relative cell sizes to properly pave spherical, cylindrical, or ellipsoidal cyst boundaries inspired by 2D histological slices showing a variety of purse-shaped cysts [23]. Alongside these input constraints, we have calibrated the model parameters against three outputs: the whole-ovary selection window duration (an upper bound at the cyst level given ovarian heterogeneity), the selection rate, and the size-increase ratio of selected oocytes.

Altogether, our approach yields a computationally efficient, spatial multiscale framework accounting qualitatively and quantitatively for wild-type oocyte selection within germ cysts, while enabling systematic perturbation analyses. As a proof of concept, we have illustrated how fate selection responds to changes in signalling input, neighbourhood sensitivity, or cytoplasmic transfer kinetics (Supplementary File, Section S3 and Figures S2–S4).

Many modelling perspectives are now open. A natural next step is to couple cyst remodelling following non-selected cell death to an explicit representation of cyst breakdown. A longer-term direction is to model cyst formation, combining coordinated synchronous germ cell divisions with somatic cell recruitment from the ovarian epithelium.

## Supporting information

Supplementary Methods and Results

## Ethics

This work required no ethical approval from a human subject or animal welfare committee.

## Code Availability

The source code, simulation videos, and robustness analysis results are publicly available at https://gitlab.inria.fr/pawkumar/oocyte-selection-3d-abm.

## Declaration of AI use

GitHub Copilot was used solely for code debugging and spelling and grammar improvements to enhance manuscript readability. It was not used for data analysis, interpretation, or scientific conclusions. All AI-generated outputs were verified by the authors.

## Author Contributions

Conceptualisation, Investigation, Methodology: PK, FCr, FCl, CA; Data Curation, Software: PK, CA; Formal Analysis: PK, CA, FCl; Validation, Visualisation, Writing – Original Draft: PK. Writing – Review & Editing: PK, FCr, FCl, CA; Funding Acquisition, Project Administration, Supervision: FCr, FCl, CA.

## Acknowledgements

The authors thank Samuel Bernard and Thi Nhu Thao Nguyen for their help in using Simuscale. We acknowledge the use of the INRIA Saclay internal cluster *Margaret* for the computational resources.

