## Supplementary Methods and Results for "A Multiscale Agent-Based Model for Oocyte Selection during Ovarian Development"


### Supplementary File

#### S1 Geometric model and encapsulation efficiency.

All cells are represented as soft spheres, with germ and somatic radii $(r_g, r_s)$ constrained by the experimentally determined volume ratio such that $r_g = 4^{1/3} r_s \approx 1.59\, r_s$.

The 32 germ cells are permitted up to 10% radial overlap, giving an effective interaction radius of $r_{\text{eff}} = 0.9\, r_g$. Assuming dense 3D packing, the aggregate formed by these germ cells has an equivalent spherical radius $R_{\text{cluster}}$, where $R_{\text{cluster}} \approx 5.0\, r_s$.

For $N = 32$ spheres of effective radius $r_{\text{eff}}$ arranged with face-centred–cubic (FCC) packing density $\eta \approx 0.74$, we estimate the equivalent spherical radius from the occupied volume. To account for the empty spaces between the packed cells—rather than assuming they perfectly fill the entire volume without gaps—the total volume is scaled by the packing density $\eta$, yielding

$$V_{\text{occupied}} = \frac{N}{\eta} \left( \frac{4\pi r_{\text{eff}}^3}{3} \right).$$

This corresponds to a cluster radius of $R_{\text{cluster}} = r_{\text{eff}} (N/\eta)^{1/3}$. Using $N = 32$, $\eta = 0.74$, and $r_{\text{eff}} = 0.9(1.587 r_s) \approx 1.43 r_s$:

$$\left( \frac{32}{0.74} \right)^{1/3} \approx 3.51 \quad \Rightarrow \quad R_{\text{cluster}} \approx 3.51 \times 1.43 r_s \approx 5.0\, r_s.$$

Surface-packing analysis shows that 128 somatic cells, arranged with a soft-sphere centre–centre spacing of $\ell = 1.8 r_s$ (corresponding to 10% overlap: $2 \times 0.9 r_s$), collectively provide an effective coverage area $A_{\text{cover}} \approx 360\, r_s^2$, which is equivalent to the surface area of a sphere of radius $R_{\text{max}} \approx 5.3\, r_s$.

Local surface coverage is approximated using hexagonal close-packing on the tangent plane (valid for locally flat regions on the sphere). The Voronoi area per cell is $A_{\text{cell}} = \sqrt{3} \ell^2 / 2$. With spacing $\ell = 1.8 r_s$, $A_{\text{cell}} \approx 2.81 r_s^2$. For 128 cells, $A_{\text{cover}} = 128 \times 2.81 r_s^2 \approx 359.7 r_s^2$. Equating this to

$4\pi R_{\text{max}}^2$ yields $R_{\text{max}} \approx 5.35r_s$.

This planar approximation slightly underestimates coverage on curved surfaces but serves as a sufficient estimate for geometries where the radius of curvature is significantly larger than the covering cells. Since $R_{\text{cluster}}(5.0) < R_{\text{max}}(5.3)$, full encapsulation is geometrically feasible. To realise this in simulation, somatic-cell centres are distributed on the aggregate surface using a golden-angle spiral method to generate near-uniform angular spacing.

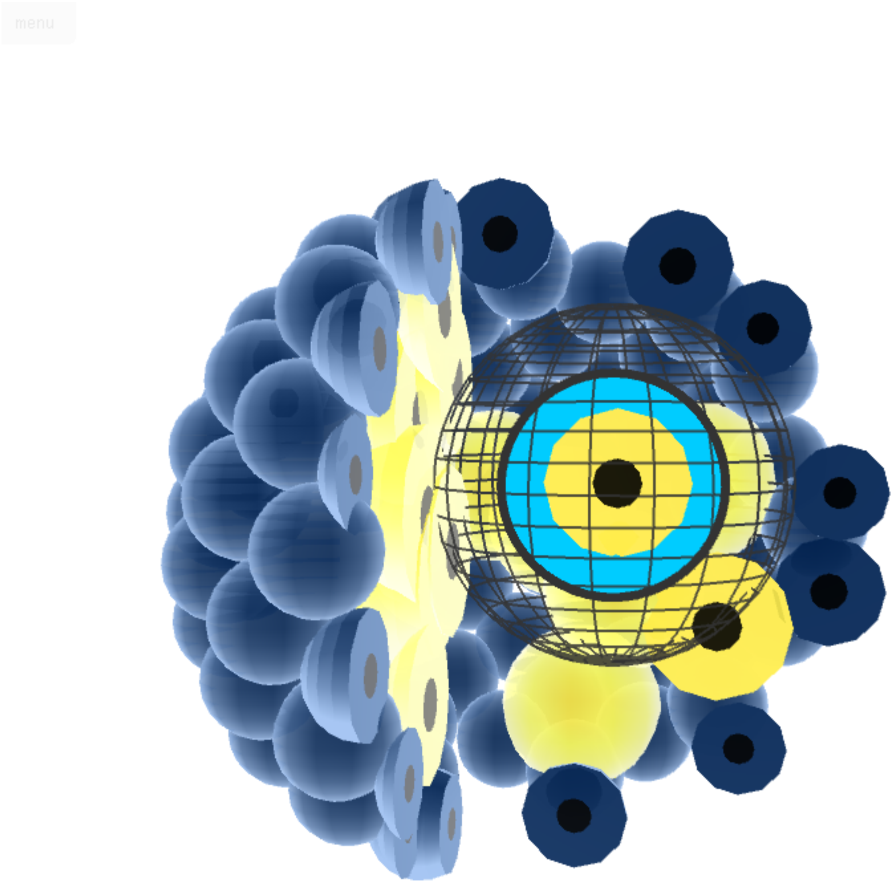


**Figure S1:** Visualisation of the neighbourhood of a representative germ cell (cell 157, encircled in cyan) within a spherical cyst. The wireframe sphere delimits the neighbourhood radius, defining which surrounding cells—somatic (blue) and germ (yellow)—are included in the computation of the neighbourhood score $S_{nbd}$. Cells whose centres fall within this radius contribute to the score of the focal cell, weighted by cell type ($\alpha$ for germ cells, $\beta$ for somatic cells). The cross-sectional cutaway exposes the interior spatial arrangement of the cyst.

### S2 Parameterisation

#### S2.1 Parameterisation of Cyst Geometry

Spatial dimensions are defined in arbitrary units (a.u.). Within a $40 \times 40 \times 40$ a.u. domain, $N_g(0) = 32$ germ cells and $N_s = 128$ somatic cells are initialised with respective volumes $V_0 = 40$ a.u. and $V_s = 10$ a.u.

The cyst is instantiated in three equivalent-volume geometries ($\approx 3591.3$ a.u.). Each features an inner germ region (seeded via random uniform distribution) and an outer somatic layer (seeded via Golden angle spiral, $\approx 137.5^\circ$) with a uniform 2.0 a.u. thickness offset:

- Spherical: Outer radius 9.5 a.u., inner radius 7.5 a.u.
- Ellipsoidal: Outer semi-axes $(7.5, 7.56, 15.12)$ a.u., inner semi-axes $(5.5, 5.56, 13.12)$ a.u.
- Cylindrical: Outer radius 6.89 a.u. and height 24.11 a.u., inner radius 4.89 a.u. and height 22.11 a.u.

These explicit boundaries ensure a tightly packed, stable initial cyst morphology of equivalent volume across all simulated shapes.

##### S2.1.1 Parameterisation of Gene Regulatory Network

Within the PDMP framework, mRNA degradation rates are set to $d_{0,o} = d_{0,n} = 0.1\,\mathrm{h}^{-1}$ (half-life $\approx 7\,\mathrm{h}$), consistent with mammalian developmental mRNAs [3]. Protein degradation is an order of magnitude slower ($d_{1,o} = d_{1,n} = 0.02\,\mathrm{h}^{-1}$, half-life $\approx 35\,\mathrm{h}$). This slow turnover provides molecular memory, integrating transcriptional history over days to buffer fate decisions against transient fluctuations.

The regulatory architecture is concisely encoded by the interaction matrix $\theta$:

$$\theta = \begin{pmatrix} \theta_{oo} & \theta_{on} \\ \theta_{no} & \theta_{nn} \end{pmatrix} = \begin{pmatrix} 5 & -4 \\ -8 & 5 \end{pmatrix}.$$

Diagonal elements represent self-activation, enabling each gene to reinforce its own expression once activated. Off-diagonal elements establish mutual asymmetric inhibition and create the toggle-switch pattern. Specifically, the pro-oocyte gene ($G_o$) exerts a relatively stronger repression on the pro-nurse gene ($G_n$) ($\theta_{no} = -8$) than vice versa ($\theta_{on} = -4$).

Protein production rates ($s_{1,o} = s_{1,n} = 0.005\,\mathrm{h}^{-1}$) and transcriptional burst frequencies (varying stochastically between a basal $k_0 = 0.1\,\mathrm{h}^{-1}$ and maximal $k_1 = 1\,\mathrm{h}^{-1}$) are determined through calibration. The mean burst size ($\gamma^{-1} = 0.4\,\mathrm{a.u.}$) dictates the amplitude of these bursts, while the system's inherent stochasticity arises primarily from the random waiting times between these burst events. To prevent spontaneous activation in the absence of feedback, the basal activation level is set to $\Phi_i = -1$, biasing the system toward the "off" state. Finally, the external signal coefficient ($\zeta = 50$) quantifies the coupling strength of the spatial score ($S_{nbd}$) to the pro-nurse gene ($G_n$). This high gain parameter allows somatic-proximal cells to overcome basal repression and reliably surpass the initial activation threshold ($[P_n]_0 = 0.4\,\text{a.u.}$).

##### S2.1.2 Parameterisation of Spatial Organisation and Neighbourhood Signalling

The sensing radius coefficient ($\lambda = 1$) defines an effective detection range $r_{\text{sensing}(t)} = 2r_{\text{focal}(t)}$ (Figure 2 of the main text). This extends detection approximately one cell radius beyond the surface, capturing immediate neighbours consistent with short-range contact-dependent signalling. The differential weighting ($\alpha = 0.03$, $\beta = 0.2$) introduces an assumed signalling asymmetry into the model: somatic contacts are weighted heavily to drive the nurse fate, whereas germ-germ interactions provide a relatively weaker baseline favouring oocyte maintenance. By heavily penalising somatic exposure, this spatial metric acts as a simplified geometric proxy for the cyst's underlying architecture. Operating under this hypothesis, the model assumes that centrally insulated cells—representing those with a presumed higher number of intercellular bridges—are biased toward the pro-oocyte state, while exposed peripheral cells preferentially adopt nurse fates. Finally, the initial activation threshold ($[P_n]_0 = 0.4\,\text{a.u.}$) sets the computational threshold at which a germ cell at baseline volume $V_0$ commits to the nurse identity, which is calibrated to ensure decisions occur within a biologically plausible window prior to overt morphological differentiation.

##### S2.1.3 Parameterisation of Cytoplasmic Transfer and Volume Dynamics

Cytoplasmic transfer dynamics are calibrated to approximate the estimated 48-hour nurse cell turnover timeframe suggested by [2]. To capture inherent uncertainty, the transfer duration is modelled using a truncated Gaussian distribution with a mean of $\mu_T = 48$ h and a standard deviation of $\sigma_T = 6$ h, bounded within the interval $[36, 60]$ h. This formulation reflects the expected variability in nurse-cell degeneration kinetics across individual cells.

Volume thresholds are defined relative to the initial baseline volume ($V_0$) to regulate this transfer process. The nucleus volume ($V_{\text{nucleus}} = 0.1V_0$) represents the baseline nuclear remnant that cannot be transferred. The dying threshold ($V_{\text{dying}} = 0.15V_0$) marks the onset of terminal death signalling, while reaching the absolute minimum volume ($V_{\text{nucleus}}$) triggers the cell's physical removal from the simulation domain. These sequential thresholds establish a computationally stable, degenerative cascade wherein nurse cells progressively shrink, enter a terminal dying state, and are eventually eliminated from the cyst.

### S3 Local Parameter Sensitivity Analysis

To characterise the effect of parameter variations and identify the model's operational regime with respect to final cell numbers, we have conducted a local sensitivity analysis on the reference spherical cyst geometry. We systematically vary four key parameters governing the gene regulatory network and spatial signalling: the initial $P_n$ activation threshold $[P_n]_0$, the external signal coefficient $\zeta$, and the neighbourhood score weights $\alpha$ (germ cells) and $\beta$ (somatic cells).

Figure S2a presents a parameter sweep across the $[P_n]_0$–$\zeta$ plane comparing the final number of oocytes across conditions (2,500 configurations: 50 values per dimension, 35 replicates each; corresponding CV distributions in Figure S3a). The data demonstrate two distinct kinetic regimes. Increasing $[P_n]_0$ strictly increases pro-oocyte survival by raising the threshold required for nurse cell commitment. In contrast, the external signal coefficient $\zeta$ exhibits strict saturation; initial increases drive more cells toward nurse differentiation, but this effect plateaus at higher values due to the sigmoidal coupling between neighbourhood scores and gene expression. From this landscape, our baseline parameters are calibrated to the specific region that reliably produces $6 \pm 1$ oocytes. Using this calibrated baseline, reducing the volume transfer rate alone delays nurse cell and volume dynamics, yielding more surviving germ cells at 240 h (Figure S4).

Exploration of the $\alpha$–$\beta$ parameter space (400 configurations; Figure S2b, CV in Figure S3b) reveals that the mean final number of oocytes remains at a low baseline across most of the domain, but increases abruptly, nearly doubling, where $\beta \gg \alpha$ (lower right). This sharp transition follows a constant ratio $\beta/\alpha$, consistent with oocyte yield depending on the relative weighting rather than on the absolute parameter magnitudes.

Finally, we have tested the robustness of the fully calibrated parameter set through $\pm 10\%$ perturbations around nominal values. These perturbations yield no significant deviations in final fate distributions (detailed results available in the code repository).

**a** **b**

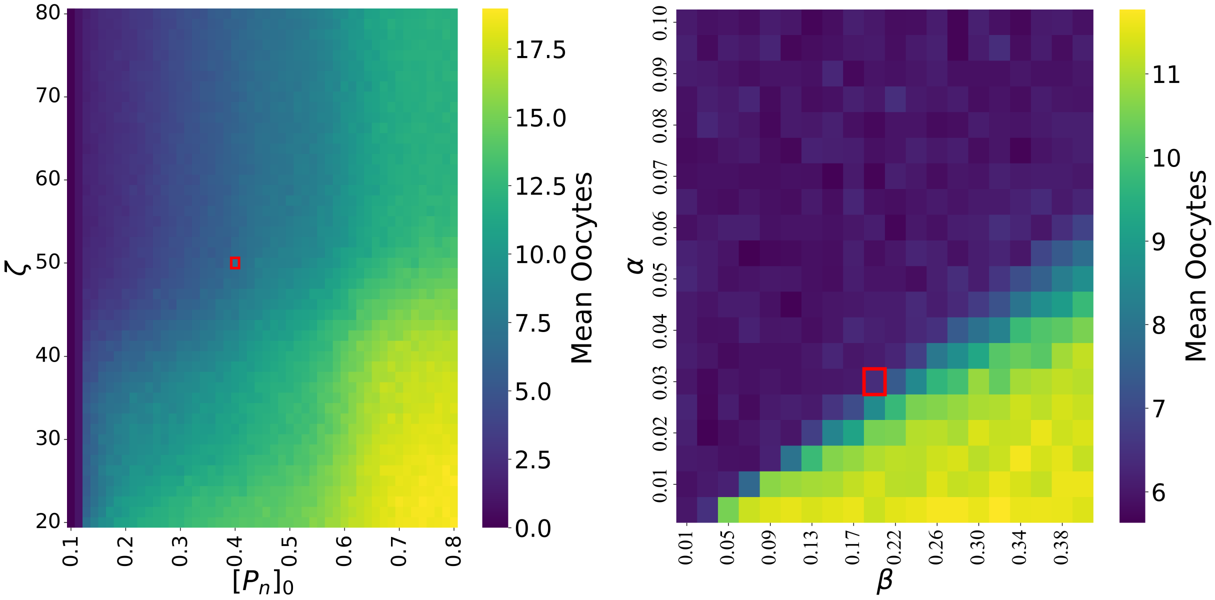


**Figure S2:** Local parameter sensitivity analysis for the reference spherical cyst. Mean oocyte counts at 240 h are shown as a function of: **(a)** external signal coefficient $\zeta$ and $P_n$ initial activation threshold $[P_n]_0$; **(b)** germ ($\alpha$) and somatic ($\beta$) cell weights for $S_{nbd}$ in Eq. (1) of the main text. Red squares indicate baseline parameters (Table 1 of the main text).

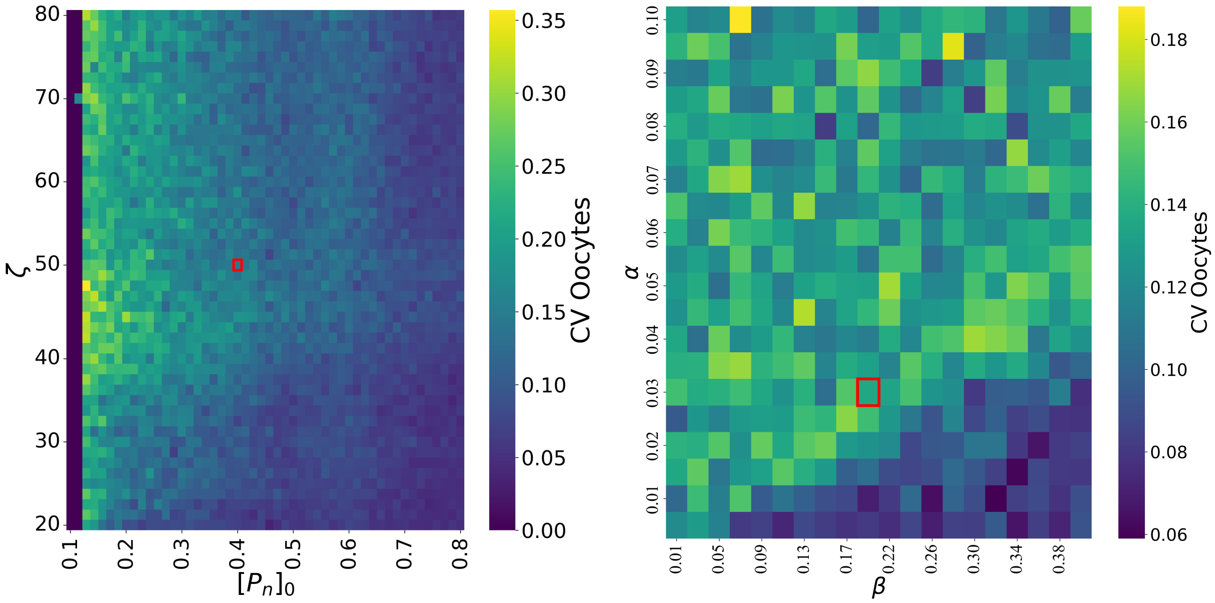


**a** **b**

**Figure S3:** Local parameter sensitivity analysis for the reference spherical cyst. CV oocyte counts at 240 h are shown as a function of: **(a)** external signal coefficient $\zeta$ and $P_n$ initial activation threshold $[P_n]_0$; **(b)** germ ($\alpha$) and somatic ($\beta$) cell weights for $S_{nbd}$ in Eq. (1) of the main text. Red squares indicate baseline parameters (Table 1 of the main text).

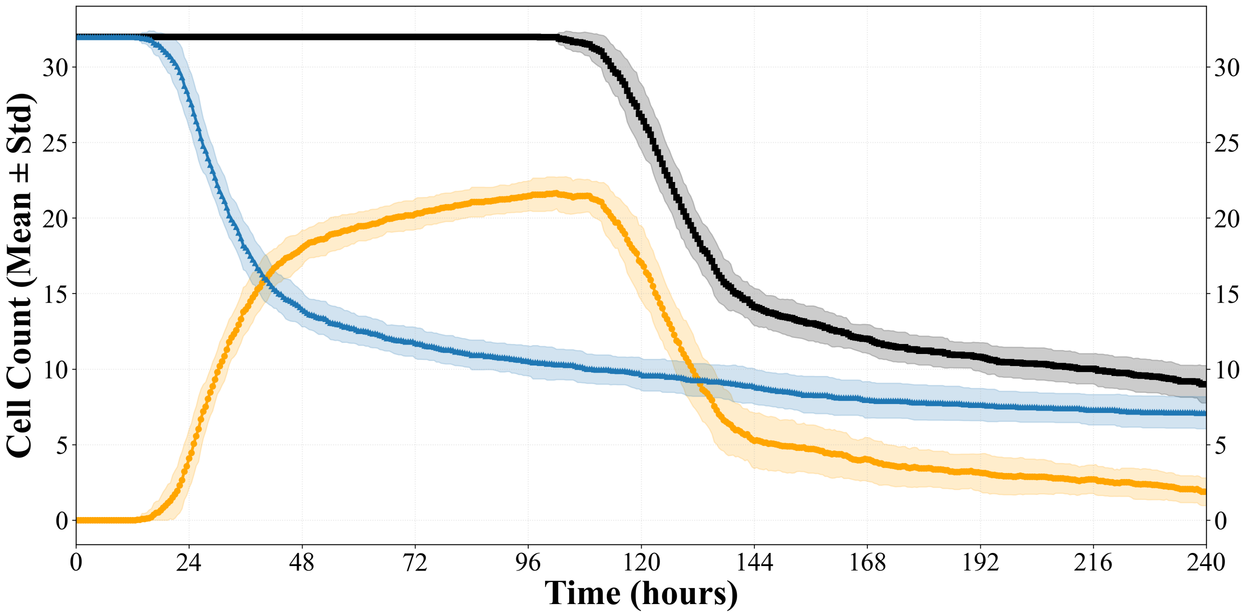


**Figure S4:** Reduced volume transfer rate delays cell dynamics and attrition. Temporal evolution of cell counts in spherical cysts over 240 hours with a lowered transfer rate parameter. Solid lines represent mean counts for total germ cells (black), nurse cells (yellow), and non-nurse germ cells, ultimately the surviving oocytes (blue) across 35 replicates. Compared to the baseline, this perturbation shifts the nurse cell peak and leaves a higher total germ cell count at the end of the simulation. Shaded regions indicate standard deviation.

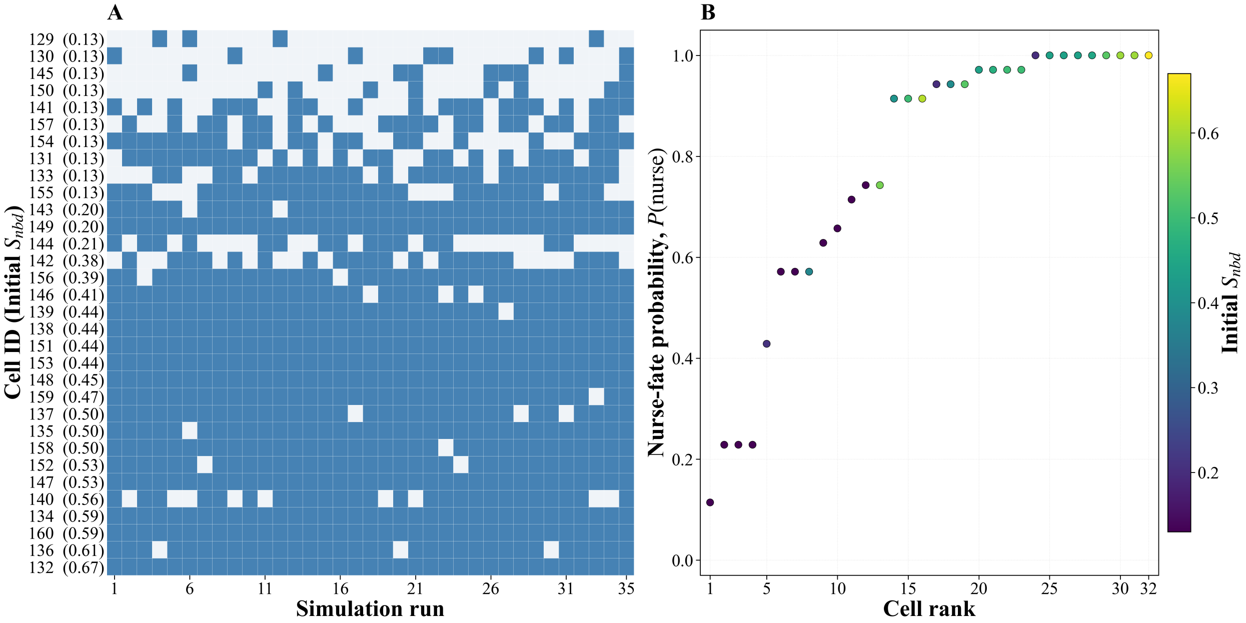


**Figure S5:** Run-to-run variation in germ-cell fate across 35 simulation runs. **(A)** Fate outcomes for 32 germ cells, with each row representing the same cell across runs and each column representing one simulation run. Blue squares indicate cells that committed to the nurse fate during the simulated period; light squares indicate cells that did not. Rows are ordered by increasing initial neighbourhood score ($S_{nbd}$), with ties resolved by nurse-cell probability. Row labels give the cell ID and its initial $S_{nbd}$ score in parentheses. **(B)** Nurse-cell probability for each cell, calculated as the number of runs in which it committed to the nurse fate divided by 35. Cells are ranked by increasing probability; point colours represent initial $S_{nbd}$, ranging from low values (purple) to high values (yellow). Intermediate probabilities indicate that the same cell acquired different fates across runs.

### S4 Statistical Analysis of Longitudinal Data

To account for longitudinal within-run correlation, we analyse the simulation trajectories using Generalised Estimating Equations (GEE) [1] with a log link, implemented in `statsmodels` version 0.14.6. Each simulation run forms a cluster, and runs are treated as independent ($N = 105$; 35 per geometry). Each run is observed hourly from 0 to 240 h, giving 241 time points per cluster. Nurse-cell and pro-oocyte counts are analysed using a Poisson family, which permits zero-valued observations. The continuous positive $S_{nbd}$ response is evaluated using a Gamma family based on unweighted run-time means. Specifically, for each run and time point, we calculate the mean across eligible pro-oocytes—restricted to live germ cells identified as pro-oocytes without nurse-cell activation—independently of the number of contributing cells per observation. For a mean response $\mu_{ij}$ from run $i$ at time $t_j$, the specification is:

$$\log \mu_{ij} = q_0 + q_1 \mathbb{I}_{\mathrm{Cyl},i} + q_2 \mathbb{I}_{\mathrm{Ell},i} + \sum_{k=1}^{6} \left( a_k + b_k \mathbb{I}_{\mathrm{Cyl},i} + c_k \mathbb{I}_{\mathrm{Ell},i} \right) B_k(t_j),$$

where $B_k(t_j)$ denotes the $k$th cubic B-spline basis function ($\mathrm{df} = 6$), and $\mathbb{I}_{\mathrm{Cyl},i}$ and $\mathbb{I}_{\mathrm{Ell},i}$ are indicator variables for cylindrical and ellipsoidal geometries, respectively, with sphere as the reference geometry. With the spline parameterisation used here, the basis functions equal zero $t = 0$. Consequently, $q_0$ represents the spherical log-mean at $t = 0$, while $q_1$ and $q_2$ represent the cylinder-to-sphere and ellipsoid-to-sphere log-ratios at $t = 0$.

All GEE regressions incorporate an exchangeable working-correlation structure with robust sandwich standard errors [1] to guarantee valid inference under potential correlation misspecification. Hypothesis testing relies on joint Wald tests across the spline basis functions: specifically testing baseline geometric differences at $t = 0$ ($\mathrm{df} = 2$), overall temporal effects ($\mathrm{df} = 6$), and the geometry-by-time interaction ($\mathrm{df} = 12$) (Table S1). Each non-spherical geometry is evaluated relative to the spherical baseline using a joint Wald test across its main effect and six geometry-by-spline interaction terms ($\mathrm{df} = 7$). Estimated marginal means and geometry-to-sphere ratios are reported at key time points, with 95% confidence intervals derived from 2,000 parametric bootstrap draws from the asymptotic multivariate normal distribution of the parameter estimates (Table S1).

**Table S1: GEE analysis of cell dynamics and $S_{nbd}$.** Joint Wald tests ($\chi^2_{\mathrm{df}}$) for the effects of cyst geometry, temporal progression, and their interaction. The analysis accounts for run-level clustering ($N = 105$ simulation runs; $25,305$ total hourly observations) using an exchangeable working-correlation structure, robust sandwich standard errors, and a cubic B-spline ($\mathrm{df} = 6$) for temporal dynamics.

| | **Nurse cells** | **Pro-oocytes** | $S_{nbd}$ |
| --- | --- | --- | --- |
| **Analysis specification** | | | |
| Family (link) | Poisson (log) | Poisson (log) | Gamma (log) |
| **Joint Wald tests ($\chi^2$)** | | | |
| Geometry at $t = 0$ (2 df) | $0.78^{\mathrm{ns}}$[a] | $11.67^{**}$[b] | $2136.39^{***}$ |
| Time spline (6 df) | $2157.04^{***}$ | $8109.60^{***}$ | $757.68^{***}$ |
| Geometry $\times$ time spline (12 df) | $62.21^{***}$ | $414.83^{***}$ | $442.99^{***}$ |

*Note:* Values for joint Wald tests are $\chi^2$ statistics. Significance levels: $^{***}p < 0.001$, $^{**}p < 0.01$, $^{*}p < 0.05$, $^{\mathrm{ns}}p \geq 0.05$. Spherical geometry serves as the reference in all regressions.

[a] Evaluated at $t = 0\,\mathrm{h}$, where the prescribed initial nurse-cell count is zero across all simulations. The geometry-by-time interaction test provides the primary assessment of trajectory differences in nurse-cell differentiation.

[b] The minor statistical difference at $t = 0\,\mathrm{h}$ reflects spline boundary fitting across initial cell positions and is not biologically interpreted, as all simulations share identical prescribed initial cell counts (32 germ cells).
